# Integrating short- and long-read RNA sequencing for isoform reconstruction and splicing analysis with SpliceWeave

**DOI:** 10.64898/2026.12.07.771841

**Authors:** Guojun Liu, Ningkun Xiao, Yan Shi, Xuepei Ren, Chuncheng Liu, Bingkai Hou, Yuewen Li, Hu Meng, Guoqing Liu, Yongqiang Xing, Wenze Wu, Valery A. Chereshnev, Irina A. Tuzankina, Aimin Jiang, Hongyu Zhao, Lu Cai

**Affiliations:** Inner Mongolia Key Laboratory of Life Health and Bioinformatics, School of Life Science and Technology, Inner Mongolia University of Science and Technology, Baotou, 014000, China; Department of Bioinformatics, School of Life Science and Technology, Inner Mongolia University of Science and Technology, Baotou, 014000, China; Department of Immunochemistry, Institute of Chemical Engineering, Ural Federal University, Yekaterinburg, Russia; Institute of Immunology and Physiology of the Ural Branch of the Russian Academy of Sciences, Yekaterinburg, Russia; Department of Urology, Changhai Hospital, Naval Medical University (Second Military Medical University), Shanghai, China

**Keywords:** SpliceWeave, short– and long-read RNA sequencing, splice-site correction, transcript isoform reconstruction and quantification, differential splicing

## Abstract

Short reads resolve splice junctions, whereas long reads connect them within individual transcripts. SpliceWeave integrates both data types to correct splice sites, reconstruct intron chains, quantify isoforms and test differential splicing. It uses SpliceAI scores to veto proposed boundary shifts, spanning reads to resolve competing chains, joint maximum a posteriori estimation to quantify isoforms and splice-event structure to count branch-specific fragments. In a mouse simulation, the veto preserved all 99 repairs and prevented erroneous shifts in 1,867 read observations at a single acceptor. Across five external datasets, SpliceWeave repaired 758 of 1,132 incorrect windows, 135 more than the next-best method, FLAIR. It achieved the highest exact-chain precision in HCC827 Sequin and the lowest within-gene isoform proportion error in four of five abundance benchmarks. At quarter depth, coverage rescue detected nine of 18 known changes. These results support cross-dataset splice-site repair and isoform quantification in bulk RNA sequencing.

## Introduction

Alternative splicing expands transcriptome diversity by generating isoforms that differ in coding sequence, untranslated regions and abundance. Gene-level expression cannot resolve which exon connections occur on individual molecules, how much each isoform contributes, or how these choices change between conditions. Short-read RNA sequencing provides deep local coverage, whereas long reads can link multiple splice junctions on a single molecule; both views are informative but neither is sufficient on its own. Systematic evaluations show that transcript identification and quantification remain sensitive to read properties, reference annotation and analysis choices (1–3).

Junction correction is therefore a first bottleneck. TranscriptClean uses reference and variant information to correct mismatches, small indels and splice-junction errors; FLAIR uses annotation and short-read junction support; and ESPRESSO derives high-confidence splice sites from long-read alignments and applies an error-aware correction model (4–7). When a reference annotation is provided, IsoQuant matches long reads to annotated intron chains and uses the assigned transcript to correct small splice-site shifts (5). These methods improve local coordinate agreement under their respective evidence rules, but a locally corrected junction does not establish a supported complete chain. Aggressive correction can remove a genuine low-support signal, whereas conservative filtering can leave alignment errors unresolved. The central problem is therefore to correct evidence-supported errors while retaining provenance, unresolved observations and a clear distinction between reference consistency and recovery of the true molecular coordinate.

Supported splice sites provide the starting point for reconstructing complete intron chains. IsoQuant, StringTie and bambu combine splice evidence, read compatibility and transcript-level models (2, 5, 8, 9), but even when each splice junction is supported individually, the junctions may not occur together in that order on the same RNA molecule. Truncation can reproduce a valid internal chain, shared junctions can support competing paths, and transcript-end assignment remains challenging (10). Bookend, SQANTI3 and related approaches show the value of incorporating end and contextual evidence (9, 11, 12), whereas linked-end assays and full-length enrichment provide complementary evidence (13, 14). The challenge is to reconcile original and corrected chains, preserve cross-junction support and control inferred combinations without forcing every accepted local change into a new transcript. A structure record should therefore report complete-chain evidence, terminal evidence and unresolved parent explanations separately.

Isoform quantification is complicated by reads that are compatible with several transcripts. Short reads provide deep coverage, whereas individual long reads can link multiple junctions and help distinguish isoforms that share exons. miniQuant (3) integrates data from multiple sequencing platforms. StringTie3 (2, 8) supports mixed short– and long-read input for transcript assembly and abundance estimation. IsoQuant (5) estimates transcript abundance by assigning long reads to isoforms. These approaches motivate a central question for joint quantification: how should the two sources of evidence be combined when several isoforms are compatible with the same observations? The transcript catalogue limits which isoforms can receive abundance, and synthetic mixtures with defined within-gene proportions help assess abundance allocation separately from catalogue choice (15, 16).

Isoform abundance estimates provide a basis for comparing splice-event usage across conditions. SUPPA2 infers event usage from transcript abundance, rMATS models replicate-level variation in junction and exon counts, and MAJIQ estimates changes in junction usage within local splicing variations (17–19). SplAdder uses RNA-seq alignments to augment splice graphs and quantify alternative splicing events (20). These approaches differ in how they define events and quantify evidence. Estimating the size of a change in splice usage and testing its statistical support require distinct types of evidence. Limited read support can make an event untestable even when both alternative paths are represented in the transcript catalogue.

Tools such as ESPRESSO reconstruct and quantify transcript isoforms from long reads (6). A key decision arises before reconstruction: should a long-read alignment move to a nearby catalogued junction when the sequence favors the observed boundary? SpliceWeave compares the original and proposed sites and records why it rejects a shift. The corrected reads can then be used to reconstruct complete intron chains, estimate isoform abundance jointly with short reads and test differential splicing using branch-specific fragment counts across biological replicates. We benchmark these tasks separately and apply the workflow to six prespecified splice events in a mouse model of pulmonary fibrosis.

## Results

We evaluated splice-site correction, complete intron-chain reconstruction, isoform quantification and differential splicing in separate benchmarks based on the SpliceWeave workflow (Fig. 1).

**Figure 1.**
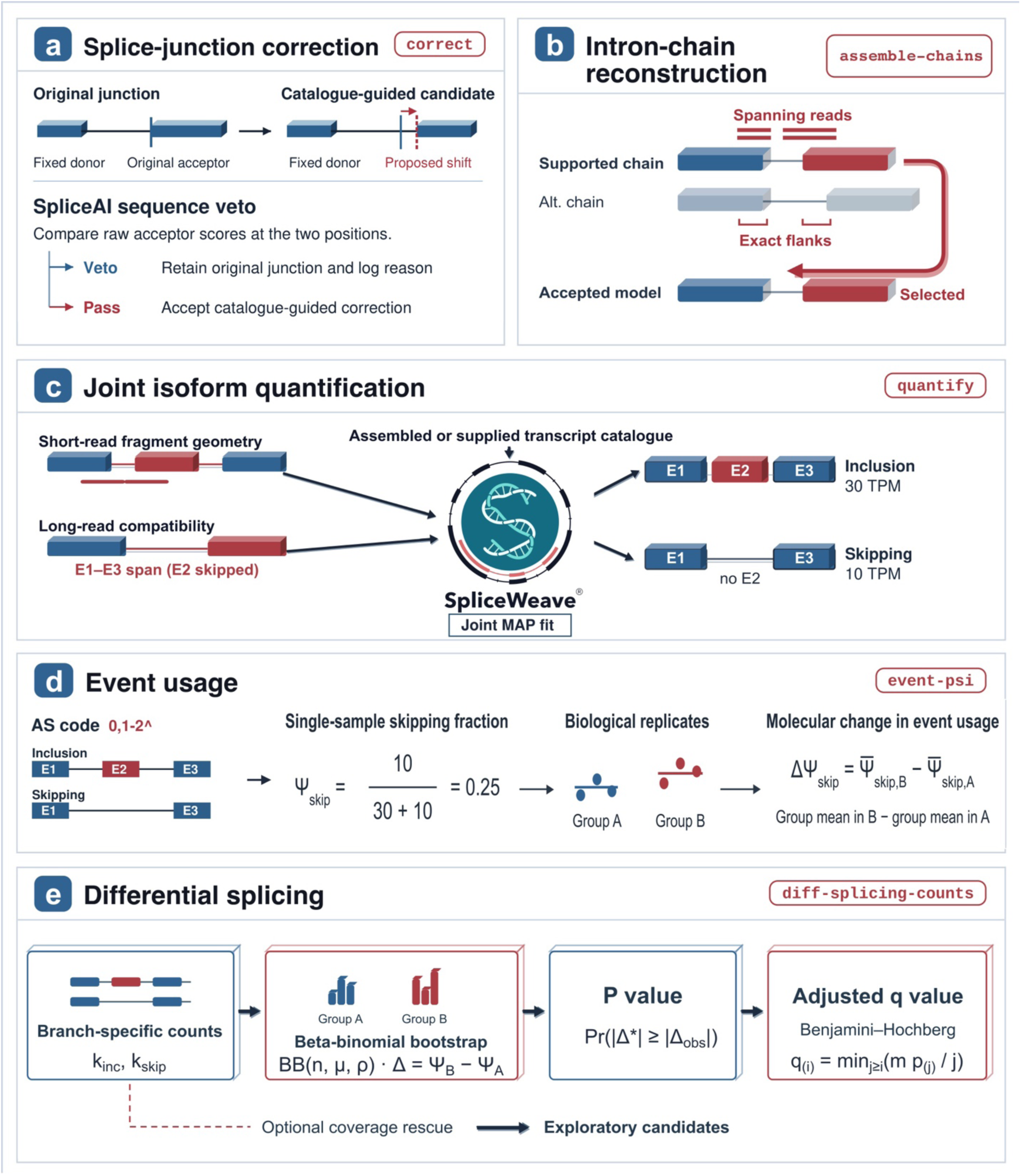
SpliceWeave workflow from matched reads to differential splicing. **a**, A trusted junction pair proposes an acceptor shift while the donor remains fixed. SpliceWeave compares raw SpliceAI acceptor scores and either retains the original junction and logs the veto or accepts the proposed correction. b, Intron-chain reconstruction using spanning reads and exact flanks. c, Joint maximum a posteriori estimation of isoform abundance from short-read fragment geometry and long-read compatibility. d, Molecular event usage is estimated from isoform abundances. For the cassette exon (AS code 0,1-2^), the inclusion and skipping isoforms have abundances of 30 and 10 transcripts per million (TPM), respectively. The skipping fraction is 10/(30 + 10) = 0.25, and the group effect is the difference in mean fractions. e, Replicate-aware differential-splicing tests use branch-specific fragment counts, a beta-binomial bootstrap and Benjamini–Hochberg adjustment. Optional coverage rescue ranks additional exploratory candidates. Coordinates, counts and abundances are illustrative.

### A sequence-aware veto prevents a recurrent boundary error at a highly covered acceptor

In the source-labelled mouse simulation, the sequence veto preserved all 99 repairs and prevented a 1-nt shift at a single *Cntn6* acceptor. This shift accounted for all 1,867 initially correct read observations damaged with the veto disabled (Fig. 2b–d and Supplementary Fig. S1h). In the external mouse chr9 benchmark, enabling the same rule reduced the number of repaired windows from 29 to 27 of 100 (Supplementary Fig. S1i). Thus, retaining a sequence-supported boundary prevented a recurrent error at *Cntn6*, but also blocked correct repairs in the chr9 benchmark.

**Figure 2.**
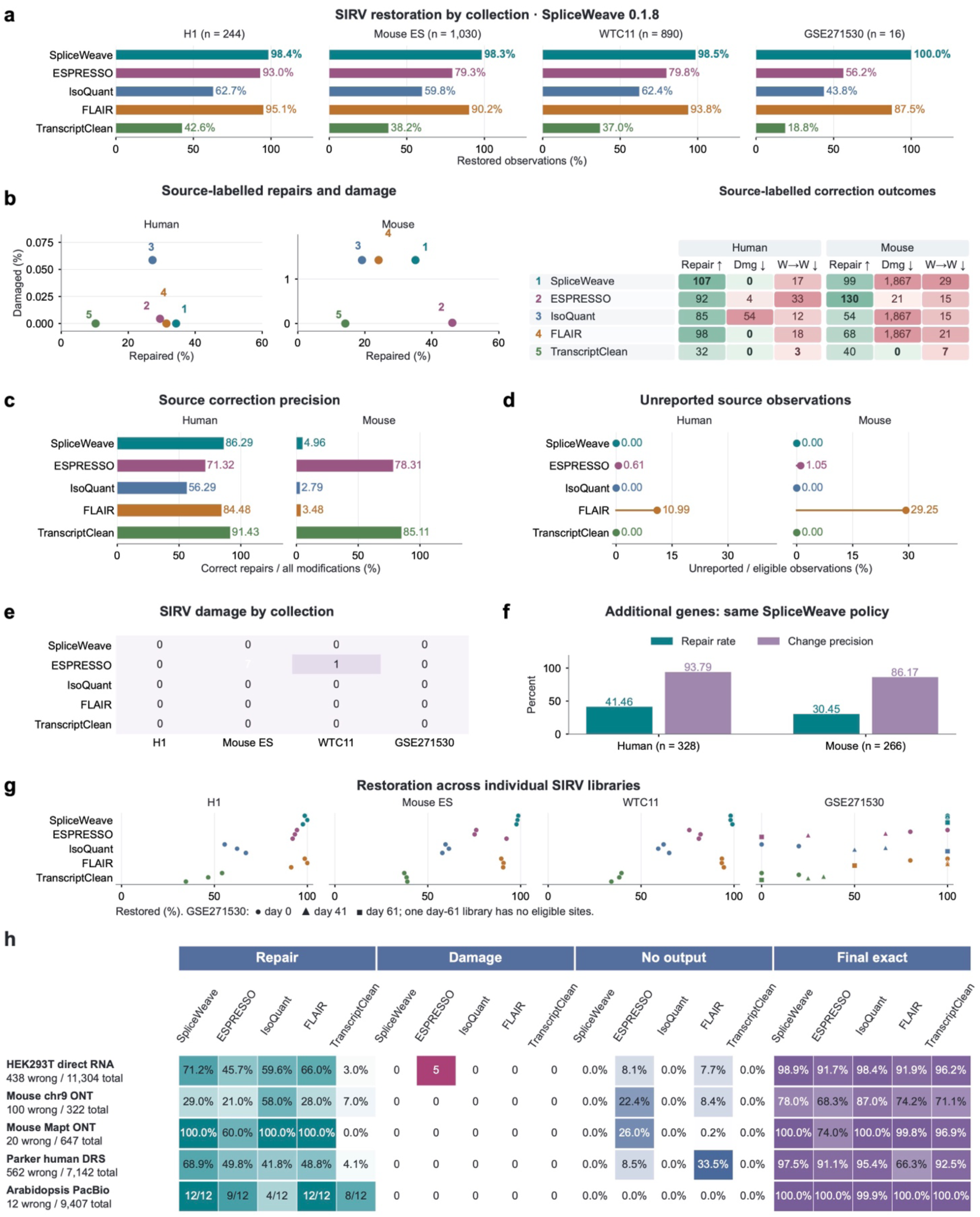
Splice-site correction across libraries and source-labelled simulations. **a**, Restoration of initially inconsistent SIRV windows by collection. b, Repair, damage and wrong-to-wrong changes (W→W) in source-labelled human and mouse simulations. The SpliceAI sequence veto was enabled for SpliceWeave. c, Correct repairs as a percentage of all modifications. d, Percentage of eligible observations without evaluable output. e, Initially consistent SIRV observations damaged by collection. f, Repair rate and change precision on additional genes. g, Restoration by library. h, Five external source-labelled simulations (HEK293T direct RNA, mouse chr9 ONT, mouse Mapt ONT, Parker human direct RNA and Arabidopsis PacBio-like reads) scored against the known molecule of origin for repair among initially incorrect windows, damage to initially correct windows, missing output and final exact agreement. Pooling windows across these simulations, SpliceWeave repaired 758 of 1,132 initially incorrect windows. Each dataset label gives its initially incorrect and total window counts.

SpliceWeave ranked first or joint first for junction repair in four of five external datasets. Pooling initially incorrect windows across all five, SpliceWeave repaired 758 of 1,132 (67.0%), compared with 623 of 1,132 (55.0%) for FLAIR, the next-best method. This difference of 135 repaired windows corresponds to 11.9 percentage points using the unrounded rates (Fig. 2h). SpliceWeave repaired 71.2% of 438 initially incorrect HEK293T windows and 68.9% of 562 Parker human windows in the external benchmarks (Fig. 2h). It also repaired all 20 mouse Mapt windows and all 12 Arabidopsis windows, tying with other methods in these two smaller datasets. On mouse chr9, SpliceWeave repaired 27 of 100 initially incorrect windows and IsoQuant repaired 58.

Across three HCT116 libraries, SpliceWeave restored catalogue consistency in 17,894 of 19,168 initially inconsistent read windows (93.35%, Supplementary Tab. S1). Native FLAIR correct restored 15,385, IsoQuant 14,282, ESPRESSO 5,554 and TranscriptClean 209. Retaining geometrically valid local corrections from both FLAIR output categories restored 17,848, narrowing the SpliceWeave advantage to 46 observations (Tab. S1). The corresponding difference in restoration rate was 0.240 percentage points (locus-bootstrap 95% interval 0.034– 0.477); across all 574,889 windows, retaining the original coordinates when output was unavailable gave a consistency difference of 0.0080 percentage points (0.0012–0.0149). No initially catalogue-consistent observation was made inconsistent by SpliceWeave, but 35 initially inconsistent observations changed to another inconsistent state. Restricting SpliceWeave to fully trusted reads restored 15,063 observations, fewer than native FLAIR. Thus, output retention explains much of the apparent native-output advantage in HCT116 (Tab. S1). Across 15 spike-in RNA variant (SIRV) libraries, SpliceWeave restored catalogue consistency in 2,146 of 2,180 initially inconsistent observations (98.44%). No initially catalogue-consistent observation became inconsistent. Fig. 2a,e,g reports restoration and damage by collection and restoration by library. Fig. S1 summarizes the SIRV library denominators, restoration and output retention. Supplementary Tab. S1 provides the dataset register and correction counts. In the source-labelled human simulation, SpliceWeave repaired 107 observations and damaged none. It changed 17 initially incorrect human observations and 29 initially incorrect mouse observations to another incorrect state (Fig. 2b–d).

### Original chain competition improves recovery without added unmatched chains

Across five human regions, five mouse regions and 15 SIRV libraries, mean exact-chain F1 for SpliceWeave was 97.0%, 95.4% and 85.0%, respectively (Fig. 3a). In the human region with 243 true chains, precision and recall were 97.9% and 97.1%; in the mouse region with 143 true chains they were 94.5% and 96.5% (Fig. 3b,c). Across 25 inputs, arbitration added 29 truth-matched chain observations without adding unmatched chains (Fig. 3d; Supplementary Fig. S2 and Tab. S2).

**Figure 3.**
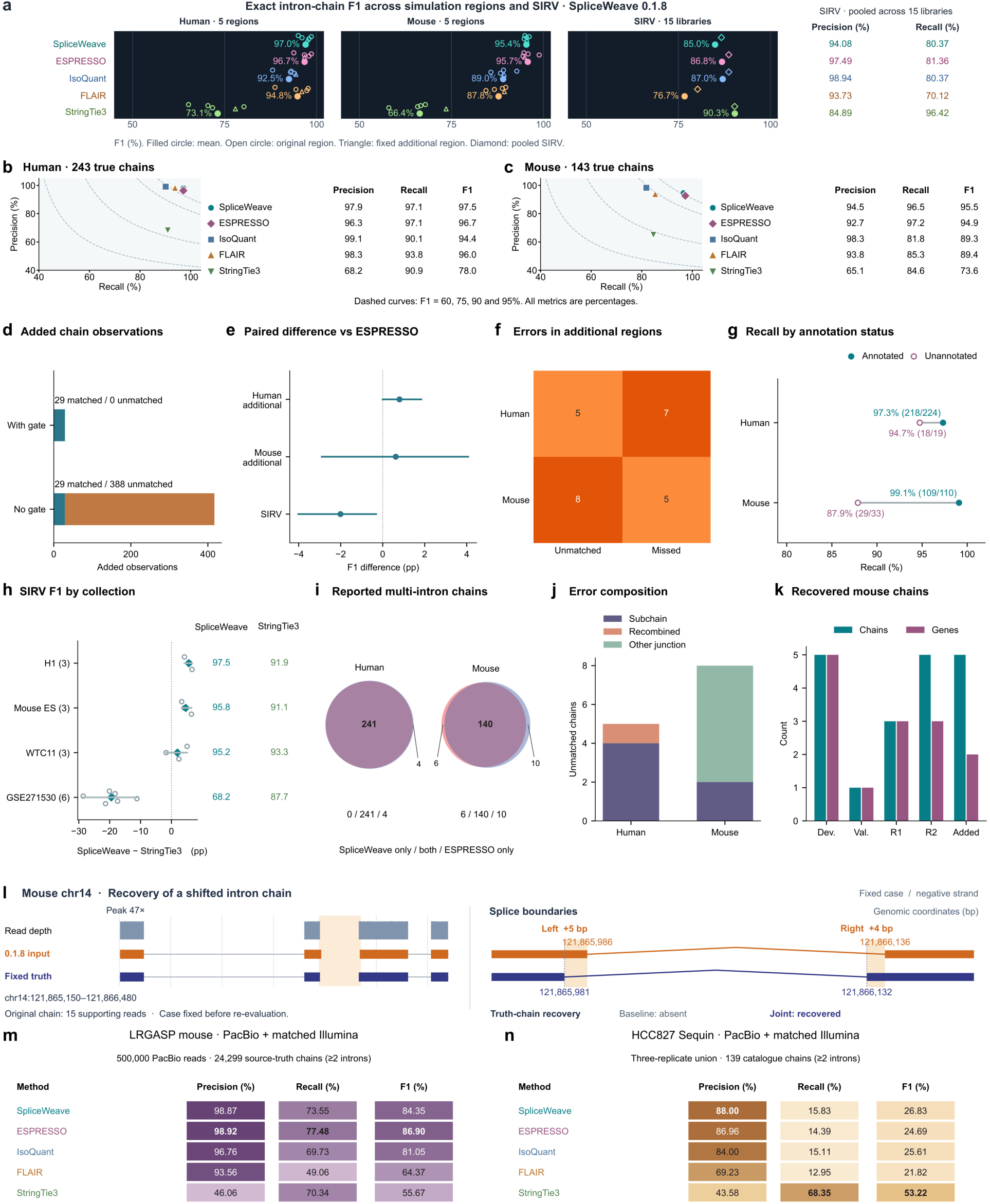
Reconstruction and evaluation of complete intron chains. **a**, Exact intron-chain F1 in five human regions, five mouse regions and 15 SIRV libraries. Filled circles denote means, open circles original regions, triangles fixed additional regions and diamonds pooled SIRV results. The adjacent columns give pooled SIRV precision and recall. b,c, Precision and recall for human and mouse chains, with F1 contours. d, Matched and unmatched observations added with and without family competition. e, Paired F1 differences from ESPRESSO. f, Unmatched and missed chains in additional regions. g, Recall by annotation status. h, Collection-level SIRV F1 and paired differences. i, Overlap of reported chains. j, Composition of unmatched predictions. k, Recovered mouse chains and source genes. l, Fixed mouse chr14 example with a shifted intron. m, Exact-chain precision, recall and F1 in the LRGASP mouse simulation. n, The same metrics for Sequin spike-ins in HCC827 libraries. SpliceWeave used sequence-vetoed corrections before reconstruction. The HCC827 benchmark pools calls across three replicates against 139 catalogue chains. StringTie3 was run in mixed-input mode using short– and long-read RNA-seq alignments.

Removing family competition added 388 unmatched chain observations without recovering any additional true chains. Removing the extra edit-distance advantage gate left the exact reported chain sets unchanged on all 25 inputs. These ablations support family competition for controlling unmatched additions. The extra distance criterion did not change the reported chain sets on these inputs (Fig. 3d). The localized raw-versus-corrected junction contrast for one rescued mouse chain is shown in Fig. 3l.

For annotation-free reconstruction in the Long-read RNA-Seq Genome Annotation Assessment Project (LRGASP) mouse benchmark, ESPRESSO achieved the highest exact-chain F1 (86.90%), followed by SpliceWeave (84.35% F1; 17,873 of 18,077 reported chains matched exactly) (Fig. 3m). Across the three HCC827 RNA-Sequin replicates, 22 of the 25 distinct chains reported by SpliceWeave exactly matched a reference chain, giving it the highest exact-chain precision (88.0%), followed by ESPRESSO (20 of 23, 87.0%). SpliceWeave ranked second for both recall (15.83%) and F1 (26.83%), behind StringTie3 (68.35% recall and 53.22% F1) (Fig. 3n).

### SpliceWeave achieves the lowest Sequin abundance error in four of five library cohorts

We compared SpliceWeave, miniQuant and StringTie3 using mean within-gene total variation (TV) error, expressed in percentage points. Lower values indicate closer agreement with the reference isoform fractions. Fig. 4a–n examines the two GSE172421 Sequin mixtures at the library, gene and isoform levels. Supplementary Fig. S3a–e shows gene-level error contrasts, and Supplementary Fig. S3f reports the number of genes with lower error for each method in each mixture and in the pooled analysis.

**Figure 4.**
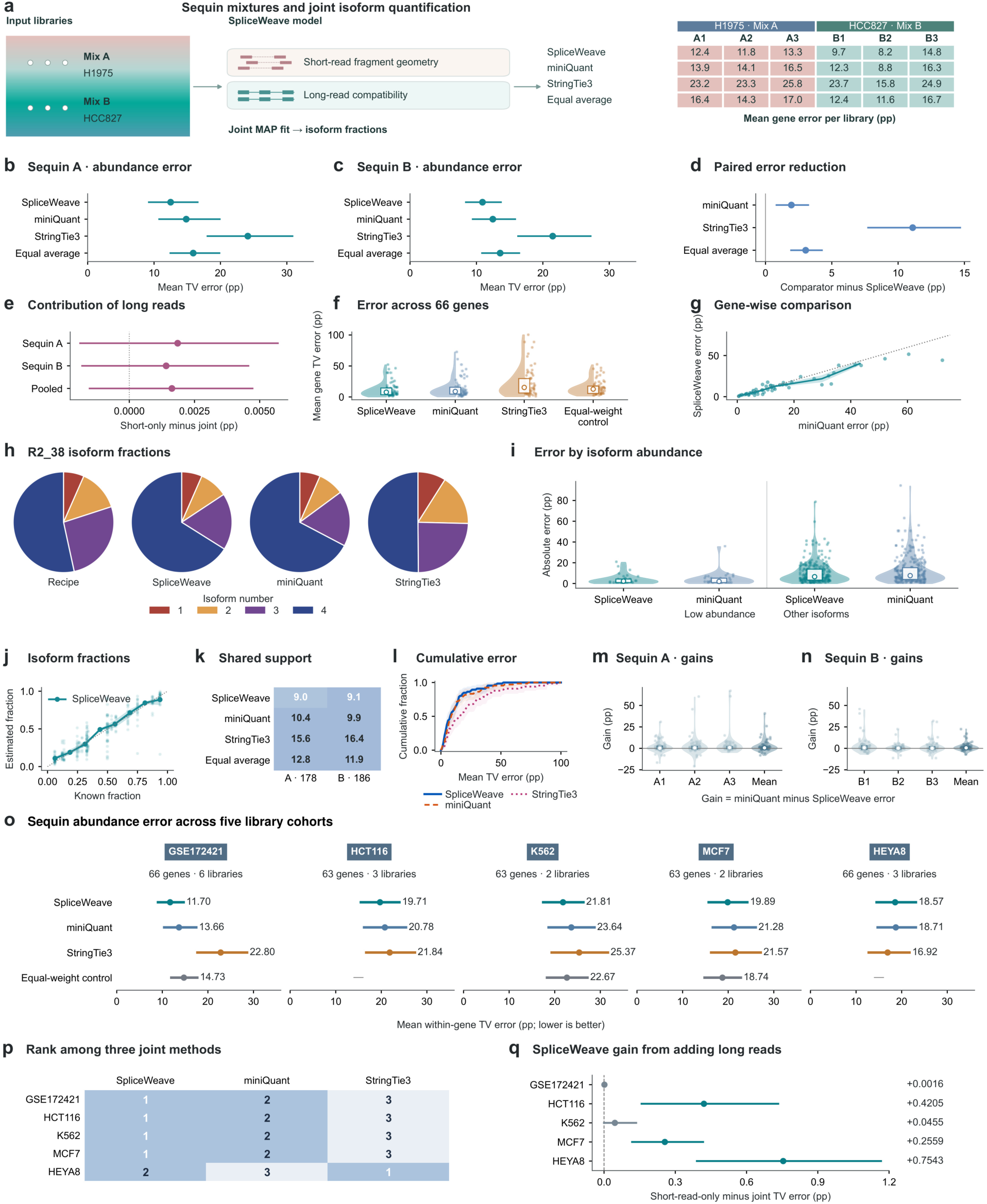
Sequin isoform abundance across five library cohorts. **a**, Sequin mixtures, joint estimation and library-level errors. b,c, Within-gene TV error in Sequin A and B. d,e, Paired method contrasts and the contribution of long reads. f,g, Gene-level errors and comparisons. h, Recipe and estimated isoform fractions for R2_38. i,j, Errors by isoform abundance and estimated isoform fractions. k, Error on shared support. l, Cumulative fraction of genes by mean TV error. m,n, Library-level and mean gains over miniQuant. o, Mean within-gene total variation error (percentage points) for Sequin spike-ins in GSE172421 and four SG-NEx cell-line cohorts. Errors are relative to the known Sequin mixture proportions. p, Among three joint methods, SpliceWeave had the lowest mean error in GSE172421, HCT116, K562 and MCF7, and StringTie3 had the lowest in HEYA8. q, Reduction in Sequin abundance error when long reads were added to short reads for SpliceWeave.

SpliceWeave achieved lower mean within-gene total variation error than both miniQuant and StringTie3 in four of five datasets (Fig. 4p). It ranked first in GSE172421 (11.70), HCT116 (19.71), K562 (21.81) and MCF7 (19.89). In HEYA8, StringTie3 had the lowest error (16.92), followed by SpliceWeave (18.57) and miniQuant (18.71). The equal-weight control had lower error than all three methods in MCF7 (18.74) and was excluded from the method ranks (Fig. 4o,p). StringTie3 used mixed short– and long-read input. Within SpliceWeave, adding long reads reduced mean error by 0.0016, 0.4205, 0.0455, 0.2559 and 0.7543 percentage points in GSE172421, HCT116, K562, MCF7 and HEYA8, respectively (Fig. 4q). These within-method contrasts measure a different quantity from the differences between algorithms.

### Coverage rescue recovers known changes at quarter depth despite similar full-depth molecular errors

We compared five event-level methods on the GSE172421 Sequin mixtures. The catalogue contained 18 known changes and 27 unchanged events. The 12 events with estimable effects across all five methods and all three sampling conditions defined a common denominator for comparing molecular error. Larger pairwise sets are reported separately (Fig. 5i; Tab. S3). SpliceWeave, rMATS and MAJIQ each detected all five known changes in the matched set under all three sampling conditions. SUPPA2 detected four, five and zero, and SplAdder detected five, five and one, respectively (Fig. 5h). At full depth, the mean absolute error in molecular change in percent spliced in (ΔPSI) across the 12 matched events was 0.715 percentage points for SpliceWeave and 0.714 for SUPPA2. At 25% depth the corresponding errors were 0.751 and 0.784 (Fig. 5d). Fig. 5f,g,i,j show the matched-event error distributions, molecular effects, paired errors and comparisons across sampling conditions.

**Figure 5.**
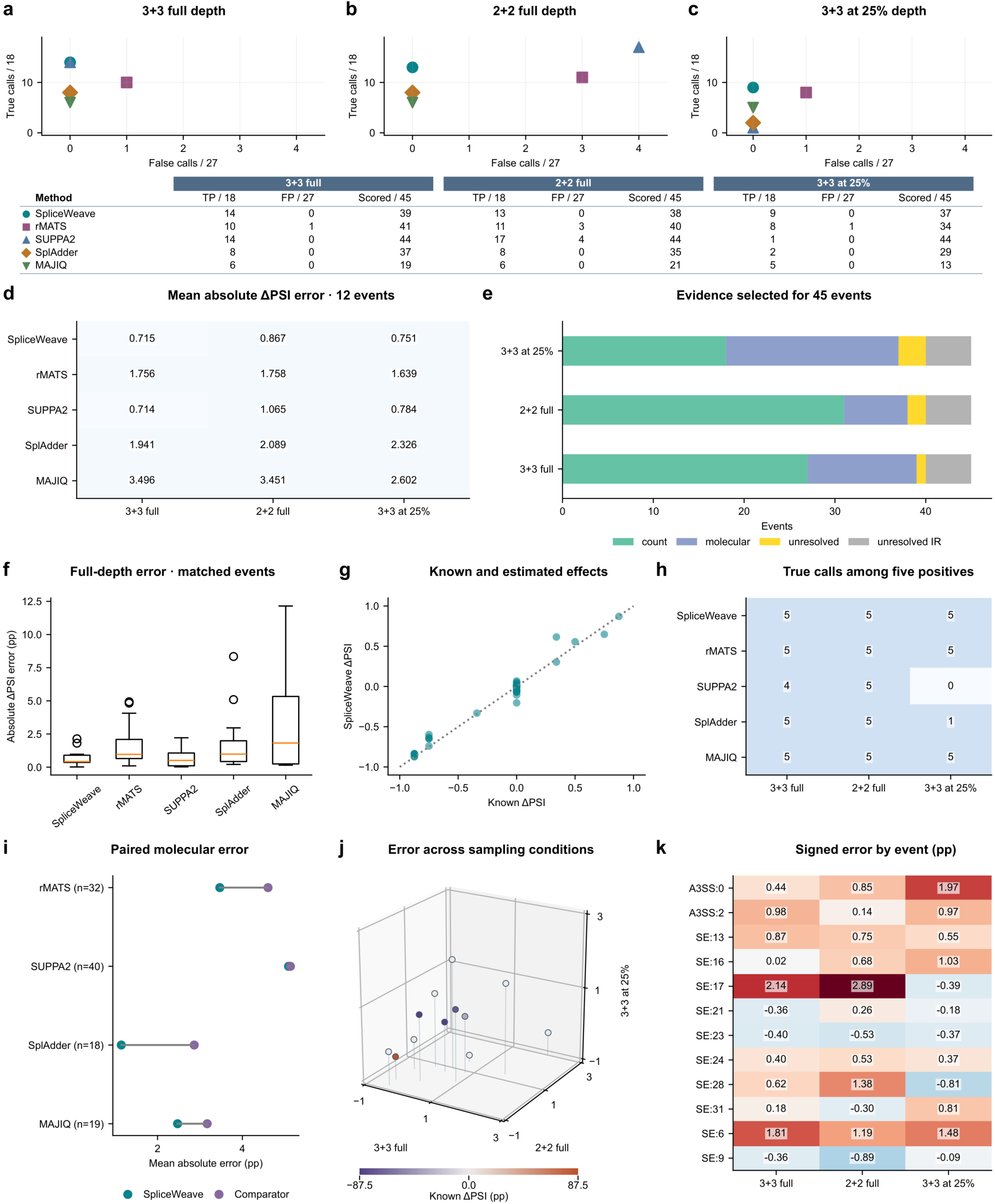
Differential-splicing performance across sampling conditions. **a–c**, All three sampling conditions draw on the same six Sequin libraries. True calls among 18 changed events, false calls among 27 unchanged events and number scored under 3+3 at full depth, 2+2 at full depth and 3+3 at 25% read depth. With optional coverage rescue enabled, SpliceWeave detected 9 of 18 changed events at 25% depth and called none of the 27 unchanged events. d, Mean absolute molecular ΔPSI error on 12 events shared across tools. e, Counts of events assigned to count evidence, molecular fallback, unresolved events or unresolved intron retention. f, Distribution of absolute ΔPSI error across matched events at full depth. g, SpliceWeave molecular ΔPSI estimates versus recipe effects. h, Number of true changes detected among the five changed events on the fixed set; each method made zero calls among seven unchanged events in these comparisons. i, Paired mean absolute molecular error for SpliceWeave and each comparator on shared events. j, Three-dimensional view of SpliceWeave signed error across sampling conditions for 12 matched events. Colour denotes the direction and magnitude of the known ΔPSI. k, Signed error by event and sampling condition; values are estimated minus known ΔPSI in percentage points.

With optional coverage rescue enabled, SpliceWeave scored 39 events at full depth with three replicates per mixture, 38 with two replicates and 37 at 25% read depth with three replicates (Fig. 5a–c). The corresponding candidate lists contained 14, 13 and 9 of the 18 known changes and none of the 27 unchanged events. At 25% read depth, SpliceWeave with optional coverage rescue detected nine known changes and SUPPA2 detected one. Neither called an unchanged event. Under the same conditions, rMATS detected eight changes and called one unchanged event. With two replicates at full depth, SUPPA2 recovered 17 changes with four false calls. Across the 12 events with effect estimates from all five tools in every condition, SpliceWeave recovered all five changes and called none of the seven unchanged events in each condition (Tab. S3). Supplementary Fig. S4 presents the event-level comparisons and sampling-condition ablations, with ablation results in Tab. S4.

We also compared methods that test genes, transcripts or local splice variations in their native units. Among 45 genes jointly testable by DEXSeq, edgeR diffSpliceDGE, DRIMSeq and JunctionSeq at full depth, the methods detected 17, 16, 20 and 19 of 20 true changes, while calling 1, 0, 5 and 6 of 25 zero-change genes. In 107 shared transcripts, DRIMSeq and satuRn both detected 40 true changes, with one and zero calls among 67 unchanged transcripts. These outcomes support reporting the sensitivity–error trade-off and the native unit of each method, rather than treating event, exon, transcript and gene tests as interchangeable. Fig. S5 and Tab. S5 report the complementary tests in their native units.

### Additional sequencing protocols support exact intron chains for 19 of 24 WTC11 targets

We retained every target on the original 24-target roster: 10 reported and 14 held models. Additional ONT CapTrap and native RNA protocols supported 19 exact chains, 13 chains with the nominated end and 12 chains with both ends on one molecule. Adding peer PacBio libraries increased those counts to 23, 15 and 14 (Fig. S6). These assays provide additional molecular evidence from the same WTC11 biological material. Nine nominated 5′ ends remained unresolved after pooling evidence across the public datasets. The exact intron chain recurred for eight of these targets.

### SpliceWeave estimates endogenous splice-event usage in individual NT and PF mouse lungs

We applied SpliceWeave to lung samples from four non-treated (NT) and four pulmonary-fibrosis (PF) mice and evaluated six prespecified splice events. Fig. 6a summarizes the module contrasts; Fig. 6b shows the per-animal short– and long-read input range. The sequence veto retained the original junction in 44 of 4,889 proposed moves across the eight animals. Correction changed 4,845 junction observations while retaining unresolved reads for downstream review (Fig. 6c; Supplementary Fig. S7 and Tab. S6). Across the eight animals, full processing retained 25,737 chains shared with the no-correction analysis, alongside 72 chains unique to the no-correction set and 154 unique to the full workflow (Fig. 6f). Exact reference-chain counts increased from 16,131 to 16,210, and reference-subchain counts from 6,620 to 6,638 (Fig. 6g). Other-animal support, chain counts and recurrence are shown in Fig. 6d,e,h and Supplementary Fig. S7; per-sample locus tracks and structures are provided in Supplementary Fig. S8.

**Figure 6.**
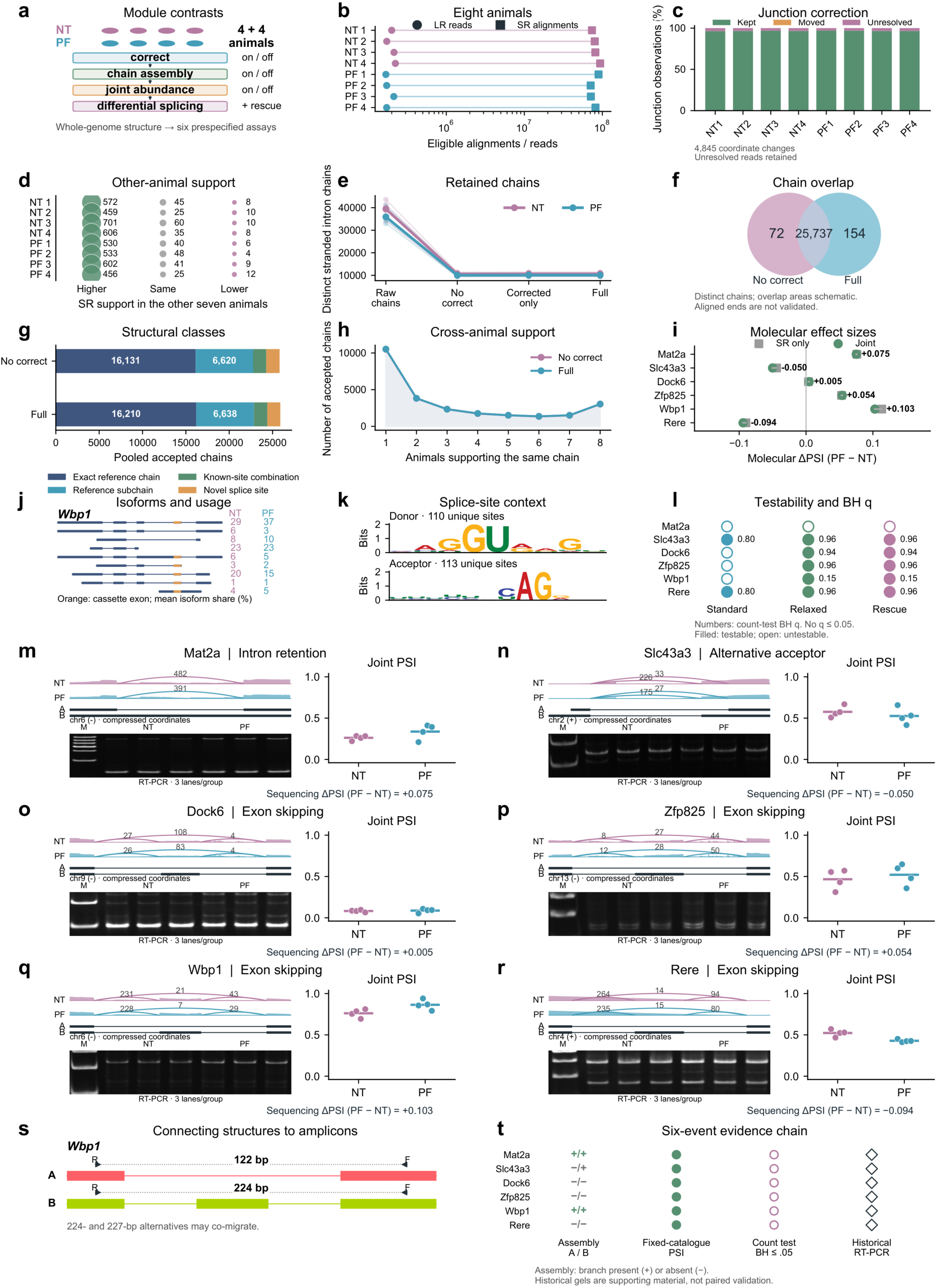
NT/PF mouse-lung application of SpliceWeave. (**a**), Module contrasts. b, Matched short– and long-read libraries prepared separately for each animal (four NT and four PF mice). c, Junction-correction outcomes with the SpliceAI sequence veto enabled; unresolved reads are retained. d, Short-read support in the other seven animals. e, Distinct stranded chains through processing stages. f, Overlap of chains with and without correction. g, Structural classes relative to the reference. h, Number of animals supporting the same intron chain. i, PF-minus-NT molecular ΔPSI under the fixed event catalogue. j, Wbp1 isoform structures and usage. k, Donor and acceptor sequence context. l, Events testable under standard, relaxed and rescue count settings; filled symbols are testable and open symbols are untestable, with BH q values shown. m–r, Six prespecified endogenous splice events with structures, per-animal joint PSI (four sequenced animals per group) and historical RT–PCR gels from a separate set of animals (three lanes per group). The dot plots report sequencing ΔPSI (mean branch B usage in PF minus NT). For the gels, nominal t-test P values for the longer-isoform fraction in the separate RT–PCR cohort (three animals per group) were 0.0324 for Mat2a (m), 0.0332 for Slc43a3 (n), 0.0054 for Dock6 (o), 0.0307 for Zfp825 (p), 0.0002 for Wbp1 (q) and 0.0266 for Rere (r). s, Wbp1 structures and predicted amplicons. t, Evidence summary across assembly, fixed-catalogue PSI, count testing and historical RT–PCR.

With a fixed event catalogue, joint molecular estimates were available for all six targets. The estimated PF-minus-NT differences were +0.075 for Mat2a, −0.050 for Slc43a3, +0.005 for Dock6, +0.054 for Zfp825, +0.103 for Wbp1 and −0.094 for Rere (Fig. 6i,m–r; Supplementary Fig. S9 and Tab. S7). These values describe conditional molecular usage under the supplied catalogue. Under the full assembled catalogue, both branches were represented for two of six events; at least one branch was represented for three events (Supplementary Fig. S10a,b). Catalogue choice changed the estimated effects for Mat2a (+0.075 versus +0.068) and Wbp1 (+0.103 versus +0.063), illustrating sensitivity of event-level estimates to the transcript set (Supplementary Fig. S10c–e). Transcript structures are shown in Fig. 6j,s and Supplementary Fig. S8. Supplementary Fig. S11a–d summarizes donor sequence motifs and junction support, and Fig. S11e–h shows the corresponding acceptor results (see also Fig. 6k). Supplementary Fig. S11i–k shows short-read coverage, primer positions and predicted amplicons for Wbp1 (i), Dock6 (j) and Zfp825 (k).

Under the standard count rule, two of the six prespecified NT/PF events were testable, and neither was significant after Benjamini–Hochberg correction. Relaxed coverage criteria and the optional rescue setting made three additional events testable (5/6); Wbp1 had a nominal P = 0.0293 but did not meet the adjusted threshold (q = 0.1465; Fig. 6l,t; Supplementary Figs. S10f and S12; Tab. S8). The relaxed settings increased the number of events that could be tested. Mat2a remained unobservable under the full-intron count rule. For Dock6, branch B includes the cassette exon. Its estimated usage was 0.5 percentage points higher in PF than in NT in the sequencing cohort (ΔPSI = +0.005, four animals per group; Fig. 6o). In a separate RT–PCR cohort (three animals per group), the gel-based proportion of the longer isoform differed between NT and PF for all six events. For Dock6, the nominal t-test P value for this gel comparison was 0.0054 (Fig. 6m–r). Supplementary Fig. S9g–i shows how correction affects molecular ΔPSI, how short-read and joint isoform shares compare, and how many long reads support each branch. Transcript structures and mean isoform shares are shown for Wbp1, Dock6 and Zfp825 (Supplementary Fig. S9j– l).

## Discussion

SpliceWeave makes the decision to retain an observed splice boundary explicit. A trusted donor–acceptor pair proposes the correction, and sequence scores at the displaced boundaries determine whether to veto it. The workflow links these decisions to intron-chain reconstruction, isoform quantification and replicate-level splicing tests. Across the five external datasets combined, SpliceWeave repaired more initially incorrect windows than any comparator. Its estimates of within-gene isoform proportions had the lowest mean error among the three methods in four of five abundance benchmarks.

SpliceWeave recovered misaligned junctions across human, mouse and Arabidopsis datasets by evaluating the donor and acceptor together. Requiring a unique nearest compatible pair constrains which boundary shifts the algorithm can accept. FLAIR uses reference annotation and short-read junction support to guide splice-site correction (4). FLAIR was the strongest external comparator for restoring catalogue consistency in the HCT116 libraries. SpliceWeave restored 17,894 of 19,168 initially inconsistent observations, compared with 15,385 in the native FLAIR correction output. Including geometrically valid corrections from both FLAIR output categories increased its total to 17,848, leaving 46 additional restorations for SpliceWeave. Moreover, restricting SpliceWeave to fully trusted reads reduced its restoration count to 15,063. Together, these comparisons indicate that retaining valid corrections on reads with unresolved junctions contributed substantially to the observed advantage. The Cntn6 example illustrates why correction should be evaluated at both the boundary and read levels. One boundary decision accounted for all 1,867 damaged observations in the mouse simulation. Protecting that acceptor preserved every repair in this dataset. On mouse chr9, the same rule blocked two correct repairs at one junction. Read counts measure the impact on alignments, whereas counts of distinct sites show how broadly that effect is distributed.

IsoQuant, ESPRESSO and StringTie3 use RNA-seq alignment evidence to reconstruct transcript isoforms (5, 6, 8). In the annotation-free LRGASP mouse benchmark, ESPRESSO achieved an exact-chain F1 of 86.90%, compared with 84.35% for SpliceWeave. Our chain arbitration addresses the specific case in which the original and corrected chains disagree. Across 25 inputs, both gate settings added 29 matched chain observations, while the number of unmatched additions fell from 388 with the gate disabled to zero with the gate enabled. Chain competition therefore eliminated the unmatched additions while retaining all 29 additional truth-matched observations in this ablation. Exact intron-chain matching establishes agreement in strand and ordered intron coordinates. Transcript ends and molecular completeness require complementary evidence, such as end-guided assembly, transcript-model curation and assays that capture linked ends or enrich for full-length molecules (11–14).

RNA sequins and SIRVs provide benchmarks with known transcript structures and input abundances. Dong et al. used RNA sequins to benchmark isoform detection by tools including bambu and StringTie2 (16), and the ESPRESSO developers used SIRVs to evaluate isoform discovery and quantification (6). In four of five datasets, the isoform proportions estimated by SpliceWeave were closer on average to the known within-gene proportions than those estimated by either miniQuant or StringTie3. The strongest comparator in HEYA8 was StringTie3 (2, 8), with a mean error of 16.92 percentage points, compared with 18.57 for SpliceWeave and 18.71 for miniQuant (3). In MCF7, equal-weight averaging yielded a lower error than any of the three joint methods (18.74 percentage points), showing that a simple weighting rule can perform well in an individual dataset. Within SpliceWeave, adding long reads reduced mean error by 0.0016 to 0.7543 percentage points under the tested conditions. These within-method gains are specific to the SpliceWeave estimator and do not isolate the contribution of long reads to differences between methods. The HEYA8 comparison leaves open which differences between estimators account for StringTie3’s lower error.

The clearest difference between SpliceWeave and SUPPA2 in this benchmark was their ability to detect known changes at reduced sequencing depth. On the 12 matched events, SpliceWeave and SUPPA2 had nearly identical mean absolute errors at full depth. SUPPA2 estimates event usage from transcript abundance (18), whereas rMATS, MAJIQ and SplAdder analyze read support for alternative splicing using different event definitions and statistical procedures (17, 19, 20). At quarter depth, SpliceWeave with coverage rescue detected nine of the 18 known changes in the 45-event catalogue, compared with one for SUPPA2. Neither method called any of the 27 unchanged events. Reporting scoring coverage alongside candidate calls shows how often the methods returned results and how many calls matched known changes. SpliceWeave therefore reports abundance-derived effect estimates separately from replicate-aware count tests. Multiple-testing correction determines which tested events meet the adjusted significance threshold.

The mouse lung analysis illustrates how molecular effect estimates and statistical testability can diverge in a biological dataset. Using a fixed transcript catalogue, SpliceWeave estimated splice-event usage for all six prespecified events. The standard count analysis could test two events. Under relaxed coverage criteria and with optional coverage rescue, five events were testable. No event met the Benjamini–Hochberg significance threshold. The estimated effects for Mat2a and Wbp1 also varied with the transcript catalogue, making it important to check whether both paths are represented before interpreting a group difference. For Dock6, sequencing estimated a small increase in exon inclusion in PF, and RT–PCR detected a group difference in the longer-isoform fraction in a separate cohort. Assessing agreement in direction and magnitude requires the RT–PCR group means or per-animal retention ratios.

SpliceWeave has several limitations. Junction correction depends on the trusted catalogue and can shift a genuine splice site that is absent from it. Exact intron-chain agreement leaves transcript ends and the origin of potentially truncated reads unresolved. Isoform quantification and event testing also depend on catalogue completeness, read coverage and biological replication. A missing splice path can prevent estimation or testing, while coverage rescue can broaden testability when informative fragments are sparse. Some libraries and candidate sets were examined during development, and several benchmarks reused constructs or biological material. Public assays may also share samples or capture chemistry with the discovery data. Independent cohorts and prospective validation on matched specimens are needed to establish generalizability. SpliceWeave was designed and evaluated for bulk RNA sequencing. It pools evidence at the library level and uses biological samples as replicates. Extending it to joint short– and long-read single-cell RNA sequencing would require barcode-aware evidence assignment, models that account for sparse and uneven coverage across cells, and inference that preserves biological replication across samples.

SpliceWeave connects each stage of bulk isoform analysis to the evidence that supports it. Researchers can inspect why a proposed junction shift was rejected, trace a reconstructed intron chain to spanning reads, and distinguish an abundance-derived change in branch usage from a replicate-supported differential splicing call. This design makes individual decisions auditable throughout the workflow.

## Materials and methods

### Datasets and units of analysis

We used public long– and short-read RNA-sequencing resources for structural, abundance and terminal-evidence analyses. LRGASP supplied human and mouse simulations with reference transcript structures and molecule-origin assignments (1). All 10,000,829 human and 20,001,396 mouse PacBio assignments matched a versioned transcript identifier. Species labels denote the mapping genome; the simulated catalogues also contain projected identifiers. Origin labels were used to construct controls and score predictions, not as reconstruction inputs. In de novo comparisons, tools received the original alignments without the source GTF or origin labels as an annotation prior. The separate trusted-junction correction benchmark supplied the stated guidance catalogue to the compared methods and is therefore catalogue-conditional. Dataset accessions, sample units and analysis roles are summarized in Tab. 1. The comparison tools and scoring rules are summarized in Tab. 2. Comparison-specific denominators and input provenance are recorded with the corresponding source data and run manifests.

**Table 1.** Benchmark datasets, accessions and analysis roles.

| **Dataset or cohort** | **Accession or resource** | **Inputs and sample unit** | **Analysis role** |
|---|---|---|---|
| **LRGASP human and mouse simulations** | LRGASP simulation archive | Matched simulated PacBio and Illumina reads; molecule-origin assignments; 10,000,829 human and 20,001,396 mouse PacBio assignments. | Source-labelled correction and chain-reconstruction benchmarks; known molecular origin is used only for scoring. |
| **RNA-Sequin mixtures** | GSE172421 | H1975 Mix A and HCC827 Mix B; three libraries per cell line. | Published isoform proportions and splice-effect truth for the structural, abundance and differential-splicing benchmarks (Figs. 3–5). |
| **HCT116 correction controls** | SG-NEx direct-cDNA replicates 3/4/5; GSE151984 run SRR13057604 | Three HCT116 libraries plus one separately frozen run; read–window observations. | Trusted-junction correction benchmark; the separately frozen run is held out from the earlier viewed cohort. |
| **HEK293T direct RNA simulation** | Zenodo 7246437 | ONT direct RNA simulation; 11,304 scored windows | External source-labelled correction benchmark (Fig. 2h). |
| **Mouse chr9 ONT simulation** | IsoQuant chr9.4M test fixture | ONT simulation; 322 scored windows | External source-labelled correction benchmark (Fig. 2h). |
| **Mouse Mapt ONT simulation** | IsoQuant MAPT test fixture | ONT simulation; 647 scored windows | External source-labelled correction benchmark (Fig. 2h). |
| **Parker human direct RNA simulation** | Zenodo 3773729 | Bham2; 7,142 scored windows | External source-labelled correction benchmark (Fig. 2h). |
| **Arabidopsis PacBio-like simulation** | Zenodo 18558565 | IsoSeqSim; 9,407 scored windows | External source-labelled correction benchmark (Fig. 2h). |
| **SG-NEx HCT116 quantification** | PRJEB44348; SG-NEx sample manifest | 3 Illumina/ONT direct-cDNA pairs, replicates 3, 4 and 5; Sequin Mix A v1. | Fixed-catalogue quantification of 63 genes (Fig. 4o–q). |
| **SG-NEx K562 quantification** | PRJEB44348; SG-NEx sample manifest | 2 Illumina/ONT direct RNA pairs, replicates 4 and 5; Sequin Mix A v1. | Fixed-catalogue quantification of 63 genes (Fig. 4o–q). |
| **SG-NEx MCF7 quantification** | PRJEB44348; SG-NEx sample manifest | 2 Illumina/ONT direct-cDNA pairs, replicates 3 and 4; Sequin Mix A v1. | Fixed-catalogue quantification of 63 genes (Fig. 4o–q). |
| **SG-NEx HEYA8 quantification** | PRJEB44348; SG-NEx sample manifest | 3 Illumina/ONT direct-cDNA pairs, replicates 1, 2 and 3; Sequin Mix A v2. | Fixed-catalogue quantification of 66 genes (Fig. 4o–q). |
| **SIRV time-course mixtures** | GSE271530 | Day 0, 41 and 61; six paired libraries. | SIRV splice-site correction and exact intron-chain reconstruction (Figs. 2 and 3). |
| **H1 SIRV spike-ins** | LRGASP H1 spike-in preparations | Three matched undifferentiated H1 libraries. | SIRV splice-site correction and exact intron-chain reconstruction (Figs. 2 and 3). |
| **WTC11** | ENCSR507JOF; ENCSR054ABL; ENCSR392BGY | PacBio, ONT CapTrap and ONT direct RNA libraries. | SIRV intron-chain benchmarking and public molecular support for the 24 nominated WTC11 targets (Fig. 3; Fig. S6). |
| **LRGASP mouse embryonic stem cells** | ENCBS648HXY; ENCBS951CRC; ENCBS418RDP | Three matched Illumina and PacBio libraries. File accessions are in Table S1. | Mouse ES SIRV splice-site correction and exact intron-chain reconstruction (Figs. 2 and 3). |
| **NT/PF mouse-lung application** | PRJNA1569011 (Illumina); PRJNA1569018 (PacBio Iso-Seq) | Four animals per group (NT and PF); short- and long-read libraries matched by animal. | Exploratory application to six prespecified events. Ethics Review (2025) No. 12. |

**Table 2.**
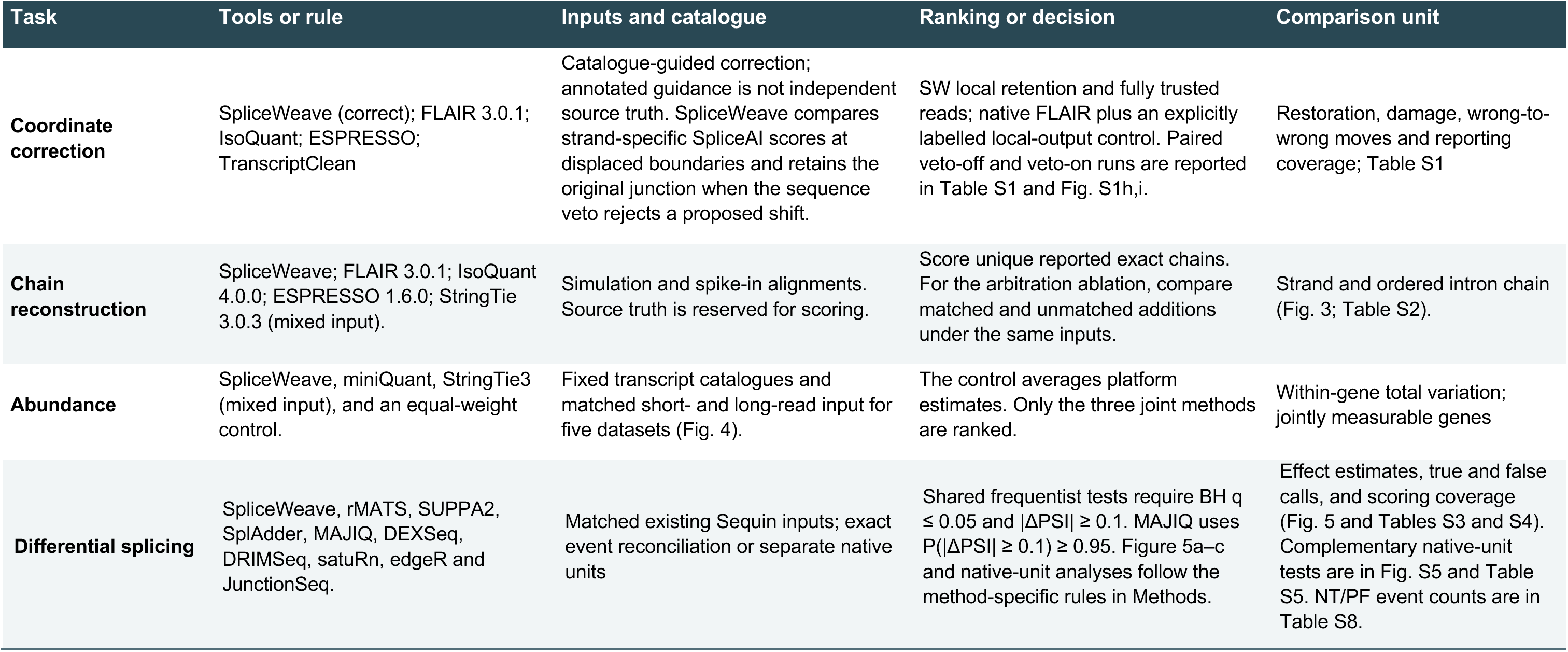
Comparison tools and operating rules. For each benchmark, the table lists the methods and controls, inputs and catalogues, ranking or decision criteria, and the units used for comparison. For coordinate correction, SpliceWeave can retain the original junction when strand-specific SpliceAI scores meet the sequence-veto criteria. Paired comparisons use the same inputs with the veto off and on (Supplementary Fig. S1h,i).

The structural evaluation unit was chromosome, transcript strand and ordered intron coordinates. Internal coordinates were zero-based and half-open; exported GTF coordinates were one-based and closed. A chain was counted once within each library-specific catalogue. Repeated observations across libraries were retained for library-level scoring but were not treated as different underlying structures. The primary complete-chain endpoint required at least two introns and exact ordered-coordinate agreement. Terminal validation used strand-aware ends and a 20-nt window unless otherwise specified. Every required end had to satisfy the stated assay-specific criterion; terminal support was not substituted for chain or source accuracy.

### Mouse model and tissue collection

Male specific-pathogen-free C57BL/6 mice (8–10 weeks old, 22 ± 2 g; n = 30) were purchased from SPF (Beijing) Biotechnology Co., Ltd. and housed at 23–26 °C and 50–60% humidity under a 12 h light–dark cycle. After 7 days of acclimatization, mice were randomly assigned to a control group (NT) and SiO₂ exposure groups of 64 and 128 days (n = 10 per group). Pulmonary fibrosis was induced by natural inhalation of SiO₂ dust (5 μm, 99%; Sigma-Aldrich) in a whole-body PM2.5 exposure system (Shanghai Tawang Intelligent Technology Co., Ltd.) for 4 h per day at 980–1,000 mg m−3 and an airflow of 17 ± 1 L min−1. The dust-generator scraper was set to 0.2 r min−1, and SiO₂ was compressed into rods (radius, 11 mm; height, 100 mm). The 128-day group began exposure first, and the 64-day group began 64 days later so that all animals were the same age at sampling. NT mice were housed under standard conditions without intervention. The 128-day group was used as the PF group in this study. Mice were anaesthetized with tribromoethanol (0.2 mL per 10 g, intraperitoneally) and euthanized by cervical dislocation. The right lung was snap-frozen in liquid nitrogen and stored at −80 °C; the left lung was fixed in 4% paraformaldehyde. The fibrosis model was assessed using haematoxylin and eosin staining, Masson staining, hydroxyproline content, serum superoxide dismutase and malondialdehyde levels, and quantitative PCR of fibrosis-related genes.

### Short-read RNA-seq

Total RNA was extracted from lung tissue from four NT and four PF mice. RNA quality was assessed using NanoDrop, agarose gel electrophoresis and an Agilent 5300 system (RNA quality number >6.5; ≥1 μg total RNA; concentration ≥100 ng μL−1; OD260/280, 1.8–2.2). Strand-specific libraries were prepared using rRNA depletion and the dUTP method and sequenced by Shanghai Majorbio Bio-pharm Technology Co., Ltd. on an Illumina NovaSeq platform with 151-base paired-end reads. Reads were filtered with fastp to remove adapters, bases with Q < 20, reads with >10% ambiguous bases and reads shorter than 20 bp, then aligned to GRCm39 (Ensembl) using HISAT2. The project report records 100.26 Gb of quality-filtered short-read RNA-seq data, with ≥10.69 Gb per sample.

### Long-read Iso-Seq

Total RNA (≥5 μg; concentration ≥300 ng μL−1; OD260/280, 1.8–2.2) was assessed for integrity using an Agilent 2100 system (RNA integrity number, RIN). Full-length cDNA was prepared using the SMARTer method, amplified, normalized, end-repaired and ligated to SMRTbell adapters, then sequenced on a PacBio Sequel instrument by Shanghai Majorbio Bio-pharm Technology Co., Ltd. Circular consensus sequencing reads (≥3 full passes and accuracy >0.90) were processed with Iso-Seq3 to obtain full-length non-chimeric reads and aligned to GRCm39 using pbmm2. A separate PacBio Iso-Seq library was prepared for each animal (four NT and four PF). Each long-read library was paired with the short-read RNA-seq library from the same animal. The NT/PF application used four animals per group with matched bulk short– and long-read BAM inputs for six prespecified events. The original files and the SpliceWeave software package are identified by SHA256 in the run provenance. The short-read RNA-seq and PacBio Iso-Seq data were deposited under NCBI BioProjects PRJNA1569011 and PRJNA1569018, respectively.

### Semi-quantitative RT–PCR

Total RNA was extracted from 20 mg of lung tissue using RNAiso Plus (TaKaRa) and quantified by NanoDrop. Genomic DNA was removed and RNA was reverse-transcribed using the PrimeScript RT reagent kit with gDNA Eraser (TaKaRa). The reaction was incubated at 37 °C for 15 min and 85 °C for 5 s. Primers for Mat2a, Slc43a3, Dock6, Zfp825, Wbp1 and Rere (Supplementary Tab. S9) were designed using Primer3 and synthesized by Sangon Biotech. PCR amplification used event-specific primers and a PCR premix from Zhuangmeng Biotechnology. Products were separated on 5% polyacrylamide gels, stained with GelRed (Beyotime Biotechnology) and imaged using a Bio-Rad gel documentation system. Bands were assigned to isoforms by comparison with the expected amplicon sizes for each primer pair (Supplementary Tab. S9). Band intensities were measured in ImageJ, and the exon-retention ratio was calculated as ERR = (Vret/Nret)/[(Vret/Nret) + (Vskip/Nskip)], where V is band intensity and N is band length. “Ret” denotes the longer isoform (exon inclusion, intron retention or the longer alternative 3′ splice-site isoform). The gel assay used three biologically distinct animals per group from an experiment conducted under the same husbandry and exposure conditions as the sequencing experiment. These were different animals from the eight sequenced mice. Each lane represents one animal. Retention ratios were compared between NT and PF groups using a t-test. Asterisks in the historical gel quantification plots indicate group differences meeting the P < 0.05 significance threshold.

### Trusted pair correction in the released correct module

The Python correct command implements a trusted-junction approach informed by FLAIR (4), with candidate selection performed on complete intron pairs. Inputs comprise one primary BED12 alignment per read and a trusted junction catalogue derived from GTF exon adjacencies, BED6 introns or STAR SJ.out.tab (21). Duplicate catalogue entries contribute their maximum supplied support rather than independent counts. STAR admission uses uniquely mapped support and excludes unstranded entries. The default admission threshold is one supporting read. Support determines catalogue membership; it is neither a calibrated probability nor a ranking weight.

For chromosome c and transcript strand s, let J denote the catalogue of complete ordered intron pairs, and L and R its sets of left and right boundaries. Coordinates are zero-based and half-open; left and right refer to genomic order on either strand, not necessarily donor and acceptor. For a read with span [S,E), its ith original intron is qᵢ = (lᵢ,rᵢ). The local candidate window is w = 10 nt on each boundary:

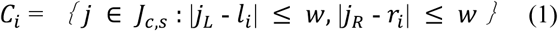

An original pair already in J is kept. If both original boundaries are individually trusted but their pair is absent, the junction remains unresolved. Otherwise, each trusted original boundary is fixed while the other may move:

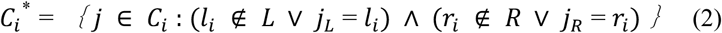

Among eligible complete pairs, correction minimizes the sum of absolute boundary displacements. Only a unique minimum is eligible; an empty set or tied minima is reviewed without movement:

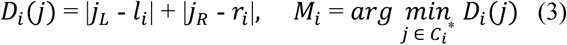

For the unique proposal j*, the default terminal-span requirement h = 8 nt is checked against the fixed read ends. This is a span check; it is not a sequence-alignment likelihood or a test of eight matched bases at every internal boundary:

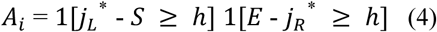

Let Uᵢ indicate the case in which both original boundaries are trusted but the original pair is absent. The preliminary action is KEEP for an exact trusted pair, APPLY only for a unique eligible proposal with adequate terminal span, and REVIEW otherwise. Unknown transcript strand always gives REVIEW:

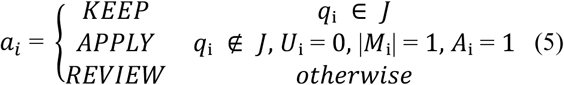

When the optional sequence veto is enabled, each preliminary APPLY decision is evaluated using raw SpliceAI site probabilities (22). For each displaced boundary, SpliceWeave compares the original and proposed coordinates on the transcript strand, using the donor channel for donors and the acceptor channel for acceptors. It retains the original junction if every displaced boundary favors the original coordinate and at least one has both an original probability ≥0.50 and an original-minus-proposed difference ≥0.25. The entire move is then recorded as REVIEW with the reason sequence_veto. The analyses in Figs. 2 and 3 used cached site probabilities. Surviving proposals are checked together along the read. Every exon and intron must remain positive in length:

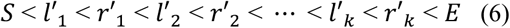

All proposed moves are checked jointly against the ordering in equation (6). When adjacent moves produce a nonpositive exon or intron, every changed junction bordering that conflict is simultaneously restored to its original coordinates and assigned REVIEW. This process repeats until valid geometry is recovered, avoiding an arbitrary winner based on iteration order. Correction preserves read ends, strand and intron count. It cannot introduce a missing junction or microexon, discover a site absent from the supplied catalogue, or establish the true molecular source.

The corrected.bed output retains every valid input read, combining accepted local moves with original unresolved coordinates. confident.bed contains the subset whose junctions are all KEEP or APPLY; this label denotes catalogue support, not experimentally verified origin. Reads with REVIEW decisions and unspliced reads are also listed in unresolved.bed. Per-read and per-junction audit files record decisions and reasons, and summary.json records parameters and input SHA256 hashes. These BED files do not replace a BAM. The assemble-chains command explicitly combines corrected.bed with original alignments and reference sequence; quantification uses the geometry of its own supplied BAMs or replay input.

### Splice-site correction benchmarks

The correction rules were fixed before SRR13057604 was scored. The three HCT116 libraries and the source-labelled human/mouse panels had already been inspected, so they are diagnostic, not newly independent validation. HCT116 contributes 574,889 invariant read–window observations at 57 Sequin loci; 137,610 alternative-window observations were tracked separately. Two malformed input reads were excluded from execution, while their three assessment observations remained in the denominator with fallback. SRR13057604 contributes 968,501 invariant windows at 62 loci. The supplied full-annotation guidance makes these catalogue-conditional tests. Repeated synthetic constructs across libraries do not provide new gene-level validation.

The isolated local-correction comparison used a 10-nt window for FLAIR correct 3.0.1 and SpliceWeave (4). Native FLAIR output and the diagnostic union of geometrically valid corrected and inconsistent BED records were scored separately, retaining missing observations in the full denominator. IsoQuant, ESPRESSO and TranscriptClean outputs were reconciled to the same read–window units (5–7). This output-retention control is distinct from the 15-bp FLAIR reconstruction setting described below. Source accuracy used 77,367 human and 142,724 mouse source-resolved observations from 120 genes per species. Three additional mouse observations with unresolved truth were omitted only from source-accuracy denominators. Catalogue-contrast intervals used 2,000 paired locus-bootstrap resamples, with seed 20261123 and all library observations of a sampled locus retained together.

Run manifests identify the software package and record the input file hashes. Correction release checks reproduced the corrected, confident and unresolved BED payloads, read-status records and decompressed junction audits on all six frozen inputs.

Current coordinate-correction evaluation uses invariant read–window observations with the original input retained as an explicit fallback for unavailable output. Catalogue restoration counts an initially inconsistent window that becomes consistent with the supplied catalogue; breakage is the converse. These outcomes do not identify the transcript source. Source accuracy is scored separately against simulated origins. Repair rate is repaired/initially_wrong; move precision is repaired/(repaired + damaged + wrong_to_wrong); damage rate is damaged/initially_correct. Missing outputs remain in the original denominator, with reporting coverage and native accuracy reported separately from fallback accuracy. Tab. S1 preserves these counts and units. Full-chain precision and recall use exact ordered intron identity and are independent of the local-correction measurements. The five external correction panels used source-labelled simulations based on HEK293T direct RNA, mouse chromosome 9 ONT, mouse Mapt ONT, Parker human direct RNA (Bham2) and Arabidopsis PacBio-like reads. Tab. 1 and Supplementary Tab. S1 identify the public inputs.

### Complete chain reconstruction with original and corrected evidence

The assemble-chains command uses the same joint policy, identified as sw-chain-family-arbitration-v2, for every input. It accepts original long-read and matched short-read BAMs, reference FASTA, inference GTF and all-read corrected.bed output. No source labels or competitor predictions are used during inference. BAMs must be coordinate sorted with identical reference dictionaries. Primary alignments require mapping quality at least 20 and NH=1 when the tag is present. Adjacent aligned CIGAR blocks must span at least one base for long reads and eight bases for short reads. Long-read identifiers must be unique within a contig, including across read groups. Correction must preserve aligned ends, strand and intron count; missing correction records retain the original geometry and are audited.

For read r, let Rᵣ and Cᵣ denote its raw and corrected ordered intron-coordinate chains. An exact original-junction witness requires ten consecutive A/C/G/T bases on each side to agree with the reference in the original alignment. Let Pgj count these witnesses among reads observing the same complete raw chain g, and let Ugj count distinct same-strand short-read templates crossing junction j. Each short template contributes at most once to a junction. An annotated chain is accepted only when an observed read has the same chain and a span contained within an annotation model with a 35-nt outside-boundary tolerance. An unannotated chain requires at least two complete-chain reads and the following evidence at every junction:

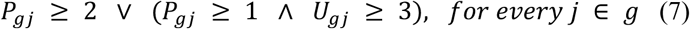

Unannotated representatives use lower-median observed ends. Accepted chains are processed from longer to shorter. An unannotated child fully explainable by an already accepted parent remains fragment_or_short_isoform, using 6-nt internal and 35-nt outer containment tolerances. Annotated representatives retain the supported annotation span. These rules identify chain representatives, not experimentally validated complete termini or molecular origins.

We retain evidence_replay as the baseline stage. Let Eᵣ indicate that the raw chain passes the preceding selection, has at least two raw-chain reads, preserves strand and intron count relative to the corrected proposal, and has at least one changed raw junction. Every changed raw junction must have a perfect witness on the focal read and at least two perfect witnesses from that same complete raw chain. Let Jᵣ = Rᵣ ∖ Cᵣ be these changed raw junctions. Baseline recovery additionally requires at least three short templates per changed junction:

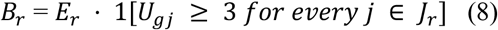

The additional recovery branch preserves the provenance of every original chain within a shared correction target. For a corrected chain c, its family contains all eligible reads with Cᵣ = c. Within that family n_g counts reads whose raw chain is g, and n_runner is the largest count of any other raw chain, or zero when there is no competitor. Families compare ordered coordinates without splitting identical geometry by strand; direction is resolved separately. The raw-chain dominance score is:

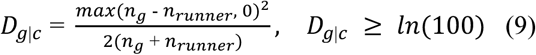

This is a conservative support-contrast gate with a fixed threshold, not a calibrated probability, P value or false discovery rate. Support counts are distinct read IDs and may include correlated amplified molecules. A weak or tied raw-chain explanation retains the baseline decision rather than forcing an original/corrected union.

We also compare the raw and corrected junction using the same observed query substring qᵣⱼ and the same outer genomic anchors. Each side contains 10–20 consecutive aligned exon bases. The corrected reference substring must lie inside these anchors. Ambiguous bases, insufficient anchors and unscorable windows do not authorize recovery. With ED denoting unit-cost global Levenshtein distance, define:

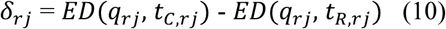

Let Mgj count same-raw-chain reads that have a perfect original flank and a strictly positive δ at junction j. The extra recovery branch requires the focal read and at least two same-chain witnesses to favour the raw geometry at every changed junction. It does not require the baseline’s three short templates, but never discards a recovery already accepted by the baseline:

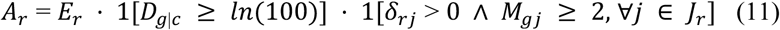

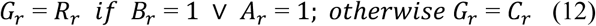

A raw geometry with fewer than two introns is ineligible for the extra recovery branch. Original/corrected junction-count or strand conflicts do not authorize forced geometry recovery. Every eligible read retains exactly one final geometry and one identifier; whole-chain selection is then recomputed from these resolved reads. No disconnected junctions are concatenated to manufacture a chain.

For strand arbitration, let Tⱼ be the set of annotation-supported directions at junction j, and Mⱼ be its canonical reference-motif direction when present. We recognize GT–AG, GC–AG and AT–AC and their reverse complements. Their union Vⱼ defines a site constraint. A singleton is informative; an empty or conflicting set is neutral. Let Hₛ be the number of sites whose singleton constraint is s:

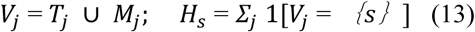

Let W be the set of directions of span-compatible annotated complete chains. The direction can change to s only when every informative site agrees with s, and there are at least two informative sites or one informative site plus W = {s}:

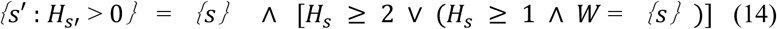

When the direction criterion is not met, the current strand is retained. Conflicting informative sites are not resolved by majority vote. The audit records original, corrected and final chains and strands; baseline restoration reasons; raw-family counts and competing counts; sequence comparisons; and model admission or withholding. This independent Python implementation draws on evidence-handling principles in ESPRESSO (6), but does not import its modules or claim to reproduce its complete search or alignment model.

### Complete chain benchmarks and matched ablations

We evaluated the fixed joint rule on 25 inputs: 15 SIRV libraries and ten human/mouse regional simulation panels. The final human and mouse panels each comprised 40 coverage-selected genomic components from existing simulations, chosen after the second-round source-code and parameter freeze. Their 95 human and 53 mouse source genes did not overlap previously used source genes. Predictions were sealed before the new source labels were opened. These are newly held-out regions from previously used resources, not independent biological libraries. Previously inspected panels remain development or regression evidence. The primary endpoint is an exact chromosome-, strand– and ordered-coordinate match for a chain containing at least two introns; it is not a terminal-coordinate or abundance endpoint. We record added/lost truth matches and added/removed unmatched chains. Under these known catalogues, unmatched calls are benchmark errors; that designation is not transferred to unannotated real-sample transcripts (1).

All six prespecified conditions used identical inputs: evidence_replay baseline, raw-chain recovery without direction arbitration, direction arbitration alone, joint, joint without the edit-distance advantage gate, and joint without family competition. The last control retains original-chain and perfect-witness requirements. There were 150 model inferences and eight new native runs: ESPRESSO, IsoQuant, FLAIR and StringTie3 Mix on each final human/mouse panel. Existing native outputs on the previous 23 inputs were reused with their archived provenance. We used 2,000 paired cluster-bootstrap resamples for F1 differences, with genomic components for the new panels, loci for earlier panels and SIRV loci retaining repeated library observations. SIRV observations of one chain in multiple libraries are not independent structures. Source tables, denominators, locked configurations and release-replay checks accompany Tab. S2. Earlier unsuccessful recovery variants remain in the development archive and are not alternate per-dataset defaults.

### NT/PF biological application and assay limitations

The SpliceWeave analysis used the six prespecified event definitions for Mat2a, Slc43a3, Dock6, Zfp825, Wbp1 and Rere. We coordinate-sorted copies of the targeted BAM inputs after the quantifier detected inconsistent record order in the long-read files. Frozen geometry_MAP_joint quantified the supplied transcript catalogue separately for each animal. The event-psi adapter projected joint TPM onto the annotated A/B branches, and the reported group effect is the difference between equally weighted animal means. The count module consumed the saved short-read branch-count table for these same animals and events. It used 9,999 bootstrap draws, BH adjustment within IR and non-IR families and the default minimum of 20 informative fragments per animal. Optional coverage rescue used the matching event-psi output and a minimum of one informative fragment per animal. Its additional score is exploratory. Count P values test observed fragment fractions and do not test the molecular ΔPSI estimate. The analysis uses previously selected targets and cannot independently validate a biological effect. For the eight-animal analysis, junction correction used precomputed strand-specific SpliceAI scores on GRCm39. All four NT and four PF libraries were evaluated with the same veto thresholds before full-chain reconstruction and joint quantification.

### Public molecular support for the WTC11 target panel

We retained the 24 nominated targets and original coordinates, including every withheld target. Public LRGASP ONT CapTrap (ENCSR054ABL) and ONT native direct RNA (ENCSR392BGY) alignments were screened on the nominated chromosome and strand. A read had to match the complete ordered intron chain. We then tested whether its strand-aware nominated end, or both termini, fell within 20 nt on that same read. For each target, two other PacBio libraries were assessed separately from its own discovery library. We counted each target once when combining assays. These data reuse the same WTC11 biological material. Negative results may reflect coverage or incomplete read ends. Molecular recurrence leaves the source of other reads at the locus unresolved (1, 14).

### Native observation likelihood for joint abundance estimation

The released quantify command implements the frozen geometry_MAP_joint model on a fixed transcript catalogue. It accepts GTF exon models and matched coordinate-sorted RNA-seq and Iso-Seq BAMs, or a JSON geometry replay file. The BAM dictionaries must match in contig names, lengths and order. Eligible unique primary alignments have mapping quality at least 20 and aligned junction anchors of at least eight bases. Read-group and query name identify a short-read fragment. Secondary, supplementary, duplicate-marked and QC-failed alignments are excluded. One or two eligible mates define a short-read observation; transcript strand follows XS or ts when available. Short-read compatibility requires exact intron connectivity within the observed span and no extension outside the model; long-read terminal compatibility allows 50 nt. No competitor estimate, mixture concentration or source label enters fitting.

Short-read fragments are projected into transcript coordinates. Paired observations contribute a transcript-specific insert length, whereas a remaining single mate contributes a single-read geometry. For insert calibration, a pair must have the same projected insert length under all compatible models and belong to one inference gene. The background for a gene excludes that gene’s calibration histogram; SIRV constructs are excluded by locus. The frozen distribution has support from 1 to 3,000 nt and is Gaussian-smoothed with a bandwidth estimated from the remaining histogram. Empty calibration backgrounds use an audited uniform fallback. We integrate valid start counts with 256-point quadrature, enforcing the eight-base anchor requirement. Observed members with nonpositive quadrature exposure receive a 10⁻⁹ exposure floor, with the number of such adjustments recorded.

Let bₜ = exp(zₜ) denote relative transcript abundance. For short-read observation class i, Aᵢₜ is its compatibility-weighted fragment probability, nᵢ is its count and k(i) denotes the mate-count/read-length pattern. Eₖₜ is the expected number of valid starts for pattern k on transcript t, and Nₖ is the total count in that pattern. Lⱼₜ indicates compatibility of long-read class j with t and mⱼ is its count. With z̄ denoting the mean active log abundance, we minimize the following negative log posterior:

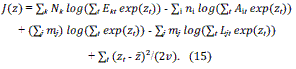

The first two terms represent short-read geometry and sampling exposure; the next two describe compatible long-read observations. The final term regularizes relative log abundance. We first obtain a short-read maximum-likelihood estimate, then fit short-read MAP and use it to initialize joint MAP. The prior variance is the squared scaled median absolute deviation of the initial log abundances, clipped to [1,25], and is held fixed in the joint step:

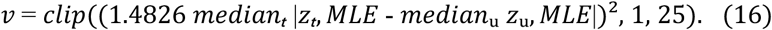

L-BFGS-B (23) minimizes the objective in equation (15) over active transcripts with log-abundance bounds [−25, 25], ftol = 10⁻¹⁴, gtol = 10⁻⁵ and at most 40 line-search steps. SpliceWeave defaults to 4,000 iterations per solve. The HCT116 quantification reruns used a limit of 16,000 iterations per solve. The corresponding function-evaluation limits are 15,000 and 80,000. The short-read maximum-likelihood fit initializes short-read MAP, whose variance is reused for joint MAP. Active abundances are normalized to one million TPM; unsupported transcripts receive zero.

### Fixed-catalogue abundance benchmark and denominator controls

The Sequin abundance benchmark used GSE172421 H1975 Sequin A and HCC827 Sequin B data, with three libraries per mixture (15, 16). Both mixtures share the same constructs: 66 multi-isoform genes contribute 198 gene–library observations per mixture and 396 in total, but only 66 distinct genes. The catalogue was supplied to all methods, so this test evaluates quantification conditional on available models rather than transcript discovery. These libraries had been inspected during development and are not independent new-dataset validation. Frozen configurations, cached observation inputs and checksums are retained with the six-library comparison package. The joint comparators were miniQuant (3) and StringTie3 in mixed-input mode (2, 8). The equal-weight control averaged platform estimates. Fig. 4o gives the numbers of genes and libraries per dataset; Fig. 4p ranks only the three joint methods. Supplementary comparisons retain their archived implementations, scoring units and denominators. The four additional abundance cohorts used SG-NEx (PRJEB44348), with matched Illumina and ONT libraries. HCT116 used three direct-cDNA pairs, MCF7 two direct-cDNA pairs and K562 two direct RNA pairs, each with Sequin Mix A v1 and 63 genes. HEYA8 used three direct-cDNA pairs with Sequin Mix A v2 and 66 genes.

For gene g, abundance error was 100 times one half of the sum of absolute differences between estimated and recipe-defined within-gene fractions. For the GSE172421 Sequin benchmark, the primary full-denominator score retained all 66 genes and assigned 100 percentage points to a missing estimate or a gene lacking input evidence, applying the same evidence mask to every method. The latter rule prevents a positive numerical floor in an unsupported gene from being mistaken for measured expression. We also reported the original positive-output convention and the subset jointly supported and estimable by all six methods; neither sensitivity subset replaced the primary denominator. Recovery coverage, low-abundance error and within-method short-only versus joint differences were reported separately.

For the paired Sequin contrasts, positive comparator-minus-SpliceWeave error indicates lower error for SpliceWeave. Repeated observations were averaged within genes before resampling. The original analysis used 4,000 paired gene-bootstrap samples (seed 20261124), preserving gene identities across mixtures. Shared constructs limit independence across mixtures.

### Molecular event effects and observed-count significance

The event-psi command maps the retained geometry_MAP_joint transcript abundances to fixed alternative paths. For event e, let TₑA and TₑB denote transcripts assigned exclusively to branches A and B; ambiguous or incompatible models are recorded separately. Molecular branch usage is ψₑs = Σ[t∈TₑB] θₜs / Σ[t∈TₑA∪TₑB] θₜs, where θ denotes fitted molecular abundance. The molecular effect is the comparison-group mean ψ minus the reference-group mean ψ. The new diff-splicing-counts command tests a different quantity: yₑs is the number of B-only fragments, nₑs is the number of A-only plus B-only fragments, and fₑs=yₑs/nₑs. Each biological sample has equal weight in the group contrast. The release preserves the existing joint-platform permutation and conflict interface; the new count test does not replace it or supply P values for molecular ψ.

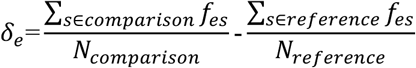

The input contains at least two independent biological samples per group and one unambiguous gene assignment per event. By default, every selected sample requires at least 20 informative fragments. Existing intron-retention observability checks remain active. Missing samples, unobservable retained branches, ambiguous genes and absence of another eligible gene for prior estimation remain explicitly untested. For group c with N◻ samples, define μₑc=meanₛ∈c[(yₑs+0.5)/(nₑs+1)], f̄ₑc=meanₛ∈c(fₑs), and aₑc=(1−1/N◻)μₑc(1−μₑc). A within-group method-of-moments estimate removes binomial sampling noise:

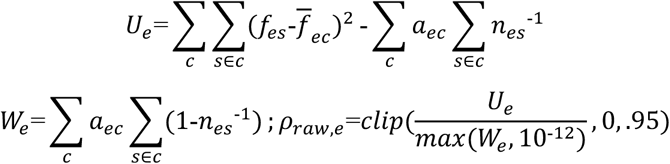

Within each IR/nonIR testing family, raw dispersions are first averaged within each gene. The prior ρ₋g is the unweighted mean over other eligible genes, excluding all events belonging to the tested gene g. With ν equal to the total number of biological samples minus two, the frozen model uses four prior degrees of freedom:

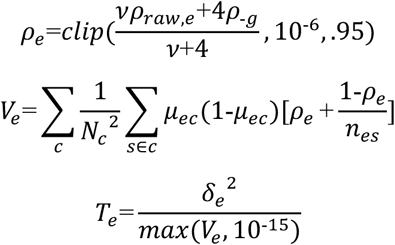

For the fitted null, μ₀ is the mean observed fraction over all samples, clipped to [10⁻⁶,1−10⁻⁶], and ρ₀=max(ρₑ,ρ₋g). With κ=(1−ρ₀)/ρ₀, independent sample-level latent fractions and counts are generated as follows:

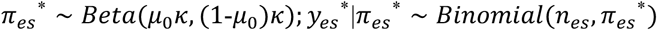

Within-group dispersion and the score are recomputed for every bootstrap draw while retaining the external gene-excluded prior. The inclusive-tail Monte Carlo probability uses B=9,999 draws:

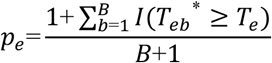

This is a conditional parametric-bootstrap P value, not an exact randomization probability. Native release calls use BH adjustment over all tested events separately within IR and nonIR (24) and require q≤0.05 and |δₑ|≥0.1. Each output records the prior, fitted dispersions, seed, eligibility, observed-count estimand and input hashes. Event seeds are the first eight hexadecimal SHA256 digits of a frozen prefix concatenated with the event ID; the benchmark prefixes were full3, n2 and depth25. Release replay reproduced all 45 tested event–condition P values across the three conditions without numerical differences. This replay establishes implementation identity, not independent statistical validation.

### Optional coverage rescue for undercovered splicing events

SpliceWeave ranks additional candidates when coverage rescue is enabled. The count model then requires at least one informative fragment per sample by default (20 in standard mode). Users can override this minimum. For an event with a valid bootstrap P value and count effect, the count branch takes priority if at least half the samples in each group have five or more informative fragments. With group size N◻ and informative count nₑₛ, this condition is

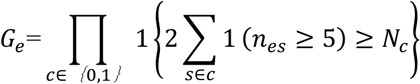

For molecular fallback, the reference and comparison groups (0 and 1) each require at least two estimated sample fractions. For each event in another gene, each pair of replicates within the same group contributes an absolute difference uᵦ in molecular branch fraction. The pair inherits its event–group mean log(1 + A+B abundance), where A+B is the sum of the two branch abundances. Bₑ contains up to 100 pairs closest to the target event’s mean log abundance across samples. The group contrast and empirical tail score are

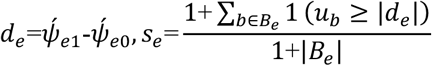

A molecular score requires at least one reference pair. The selection rule below applies in order. Molecular fallback requires finite molecular estimates and excludes retained-intron events whose retained branch is unobservable or has unknown observability. The selected score zₑ carries its own effect Dₑ, expressed as comparison minus reference. Inclusive-tail comparisons use a numerical tolerance of 10⁻¹².

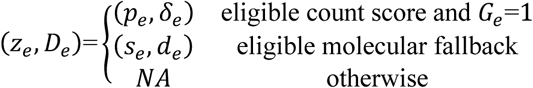

We sort the m finite selected scores in ascending order and apply the Benjamini–Hochberg rank transformation across all scored events in this contrast. An event is a candidate when its transformed score Rₑ and selected effect meet both cutoffs. The default absolute-effect threshold τ is 0.10.

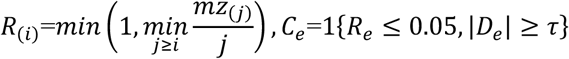

Unresolved events retain a missing score and are recorded as non-candidates. Rₑ is an exploratory ranking score. The count-only output reports the separately adjusted bootstrap P values for observed fragment fractions.

### Expanded comparison of alternative splicing methods

The event-level comparison used SpliceWeave, rMATS 4.3.0, SUPPA2 2.3, SplAdder 3.1.1 and MAJIQ 2.5.11 (17–20). Fig. S5 and Tab. S5 report complementary tests in their native units. The full-depth three-replicate, full-depth two-replicate and quarter-depth three-replicate conditions reuse the same six source libraries. They test sensitivity to sampling within one experiment.

Exact event reconciliation required matching strand, alternative paths, denominator and effect orientation. Five-tool molecular effects, five-tool significance, pairwise effect sets and native feature sets retained separate denominators. The initial 45-event catalogue was rMATS-ascertained. Mean absolute ΔPSI error used mixture-recipe truth; binary scoring defined true changes by |recipe Δ|≥0.1 and nulls by zero recipe Δ. For the frequency-based shared-event comparisons, BH was recomputed within the explicitly declared common test family and calls also required |estimated change|≥0.1. MAJIQ instead used P(|ΔPSI|≥0.1)≥0.95 and its default prior; posterior probabilities were neither treated as frequentist P values nor BH-adjusted. Multiple eligible MAJIQ anchors were resolved by lexicographic ID rather than error or posterior. Gene-bootstrap effect intervals used 2,000 resamples with all events of a sampled gene retained together.

For the 45-event comparison (Fig. 5a–c), we enabled ––coverage-rescue in diff-splicing-counts. All 18 changed and 27 unchanged events remained in their respective denominators, including unscored events. We retained native q-values for rMATS and SplAdder, applied BH to SUPPA2 P values across mapped events within each condition, and used the MAJIQ posterior criterion on exact event matches. The molecular-error panels (Fig. S4f–h) use the intersection of exact effect mappings across all five methods and all three conditions (20).

DEXSeq and edgeR used official flattened-exon counts. DRIMSeq and satuRn shared Salmon scaledTPM counts, TPM multiplied by total estimated fragments/10⁶ and rounded once; retained transcripts had count≥10 and fraction≥0.05 in at least as many samples as one group, gene totals≥10 in all samples, and at least two retained transcripts per gene. Exon filters required count≥10 in at least one-group-sized number of samples and at least two retained bins per gene. Gene calls used native q≤0.05; transcript calls additionally required observed fraction change≥0.1. satuRn used regular_FDR because fewer than 500 features precluded empirical correction. JunctionSeq used QoRTs 1.3.6 known-feature counts and its default junctionsAndExons analysis without novel-junction merging; all-result tables were scored at q≤0.05 rather than the convenience output threshold of 0.01. A DEXSeq damping/convergence warning for R2_14 in full3 was retained with the native output. Gene, transcript, LSV and cluster truth mappings remained separate (Fig. S5; Tab. S5) (25–29).

## Ethics statement

All animal procedures were approved by the Biomedical Ethics and Biosafety Committee of Inner Mongolia University of Science and Technology under Ethics Review (2025) No. 12.

## Data availability

The Illumina RNA-seq and PacBio Iso-Seq data from eight mouse lung samples (four non-treated and four pulmonary fibrosis samples) have been deposited in the National Center for Biotechnology Information (NCBI) Sequence Read Archive (SRA) under BioProjects PRJNA1569011 and PRJNA1569018, respectively. Public benchmark accessions, library identifiers and repository links are listed in Tab. 1 and the Dataset sources worksheet of Supplementary Tab. S1. Human and mouse simulations and read-origin assignments are available from the LRGASP simulation archive (https://cgl.gi.ucsc.edu/data/LRGASP/data/simulation/). Expected SIRV isoform proportions are available from Lexogen (https://www.lexogen.com/sirvs/download/). The release replay manifest records input files, library roles and checksums.

## Code availability

SpliceWeave source code, documentation and examples are publicly available under the MIT License at https://github.com/guojunliu7/SpliceWeave.

## Acknowledgements

We used AI-assisted tools for language editing, analysis-code revision, consistency checks, and figure preparation. The final manuscript check used OpenAI Codex (OpenAI, GPT-6.1, https://openai.com/codex/, accessed 22 November 2026). The authors are responsible for verifying the analyses, references, and interpretations and for the final content of the manuscript.

## Author contributions

Conceptualization, G.J.L., N.K.X., H.Y.Z. and L.C.; Methodology, G.J.L., N.K.X. and Y.S.; Software, G.J.L. and N.K.X.; Formal analysis, G.J.L., N.K.X. and Y.S.; Validation, Y.S., X.P.R. and C.C.L.; Investigation, X.P.R., C.C.L., B.K.H., Y.W.L., H.M., G.Q.L. and Y.Q.X.; Resources, V.A.C. and I.A.T.; Data curation, G.J.L., N.K.X. and Y.S.; Visualization, G.J.L. and Y.S.; Writing – original draft, G.J.L. and N.K.X.; Writing – review & editing, G.J.L., N.K.X., Y.S., X.P.R., C.C.L., B.K.H., Y.W.L., H.M., G.Q.L., Y.Q.X., W.Z.W., V.A.C., I.A.T., A.M.J., H.Y.Z. and L.C.; Supervision, H.Y.Z. and L.C.; Project administration, H.Y.Z. and L.C.; Funding acquisition, H.Y.Z. and L.C. G.J.L. and N.K.X. contributed equally to this work. H.Y.Z. and L.C. are the corresponding authors. All authors have read and approved the final manuscript.

## Highlights

- SpliceWeave integrates splice-site correction, complete intron-chain reconstruction, isoform quantification and differential splicing testing in one workflow.
- Chain arbitration added 29 matched observations with zero unmatched additions.
- SpliceWeave repaired the most initially incorrect junction windows across five external datasets combined.
- SpliceWeave had the lowest mean within-gene isoform proportion error in four of five abundance benchmarks.

## Main figure legends

**Figure S1.**
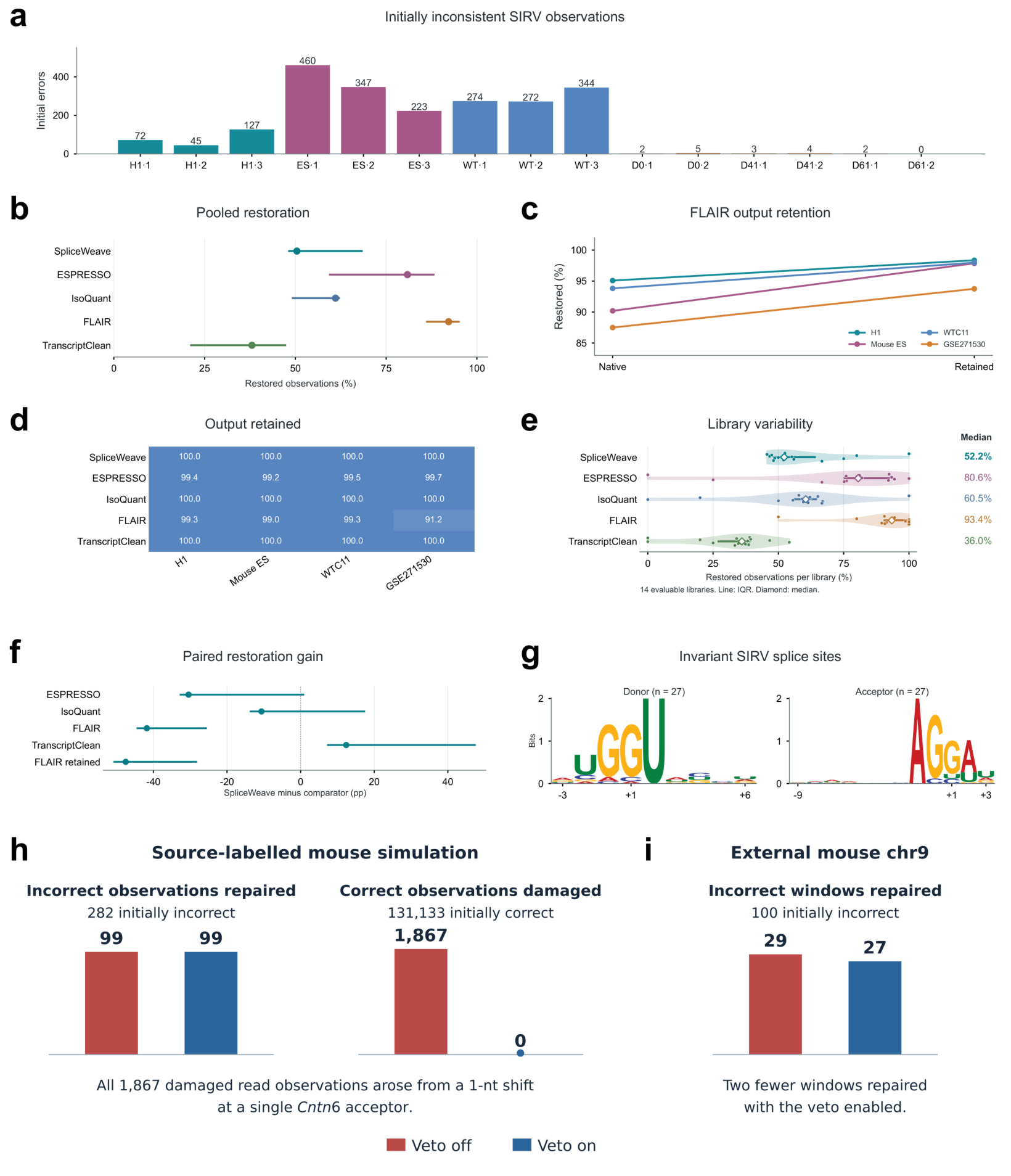
Splice-site correction by library and molecular origin. **a**, Initially catalogue-inconsistent observations in each of 15 SIRV libraries. b, Pooled restoration by method. c, FLAIR restoration by SIRV collection under native and retained-output rules. The retained-output analysis includes geometrically valid local corrections in both FLAIR output categories. d, Output retention by method and SIRV collection. e, Library-level restoration across 14 evaluable libraries. Diamonds show medians and horizontal lines show interquartile ranges. f, Paired restoration differences for SpliceWeave versus each comparator, in percentage points (pp). g, Sequence logos for 27 invariant donor and 27 invariant acceptor sites in the SIRV catalogue. h, Paired outcomes with the sequence veto disabled and enabled in the source-labelled mouse simulation. Both settings repaired 99 of 282 initially incorrect observations. All 1,867 damage events prevented by the veto involved the same Cntn6 acceptor. i, In the external mouse chr9 benchmark, the corresponding repair counts were 29 and 27 of 100 initially incorrect windows.

**Figure S2.**
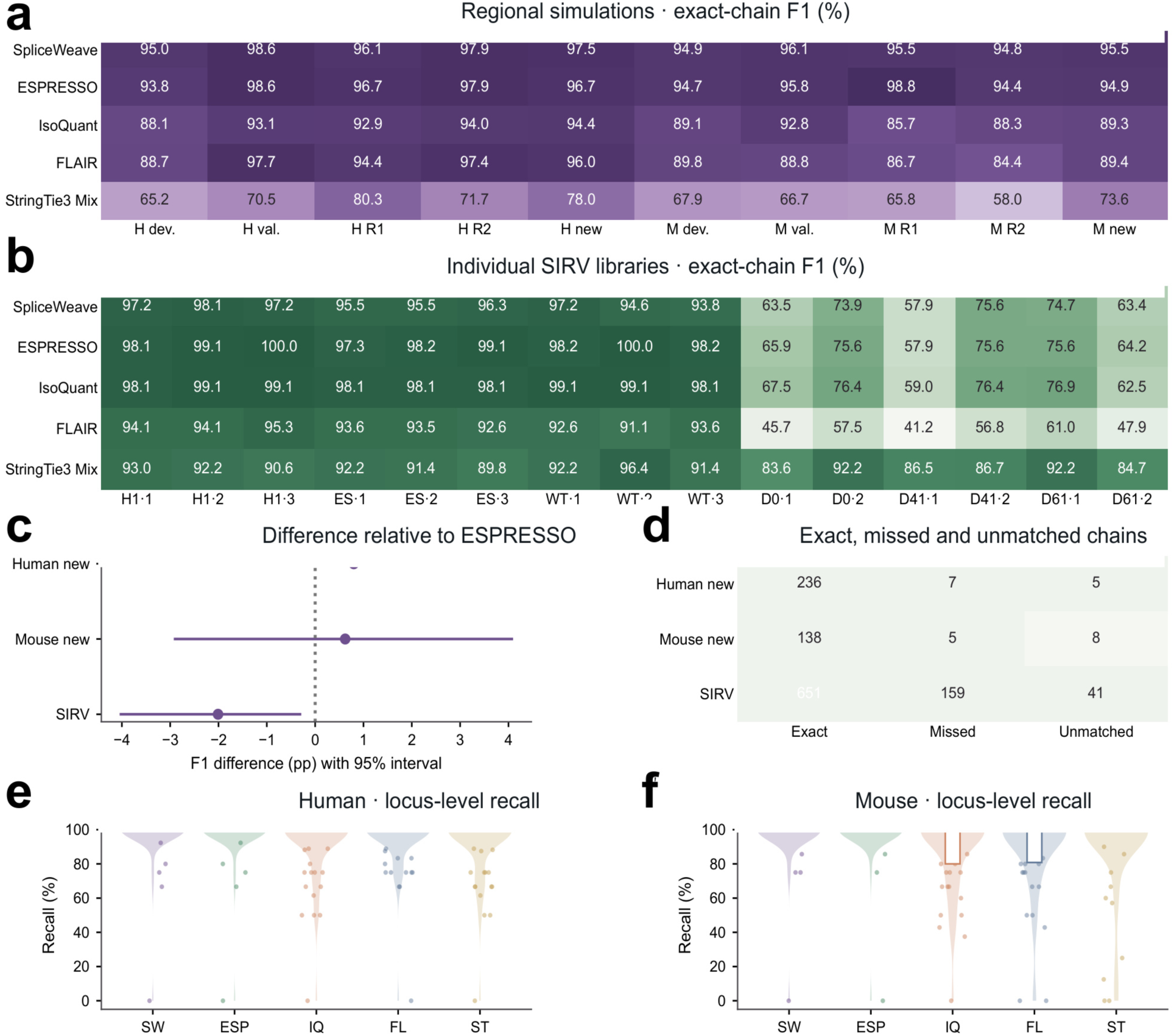
Exact multi-intron chains across 25 inputs. **a,b**, Strand-matched exact multi-intron-chain F1 for five assemblers across ten human and mouse simulation panels and 15 SIRV libraries. c, F1 differences in percentage points (pp) with paired 95% region– or SIRV-gene bootstrap intervals. d, Matched, missed and unmatched chains for SpliceWeave. SIRV counts include recurring constructs from separate libraries. e,f, Individual locus recall among truth-positive loci in the newly selected regions. Dots mark loci, boxes the interquartile range and horizontal lines the median. ESP, ESPRESSO. IQ, IsoQuant. FL, FLAIR. ST, StringTie3 Mix.

**Figure S3.**
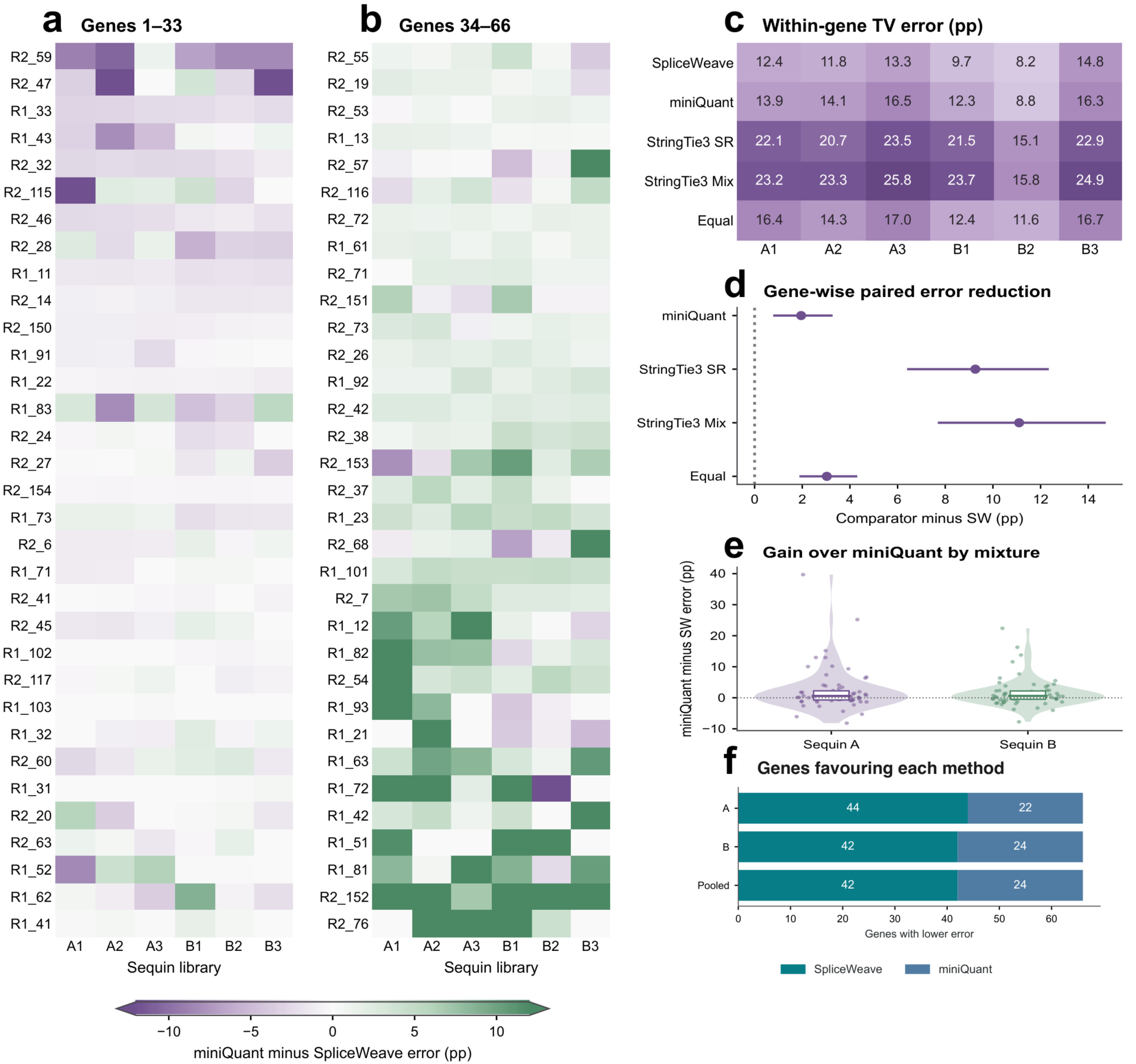
Isoform abundance across 66 Sequin genes. **a,b**, Within-gene total variation (TV) error for miniQuant minus SpliceWeave in six Sequin libraries. Genes are ordered by mean paired difference. Positive values indicate lower error for SpliceWeave; colour saturates at ±12 percentage points. c, Mean errors by library for five quantification strategies. d, Pooled paired error reductions with 95% gene-bootstrap intervals. e, Gene-wise mean differences for each mixture; boxes span the interquartile range and lines indicate the median. f, Counts of genes with lower error by method. SpliceWeave had lower error for 44 of 66 genes in Sequin A, 42 of 66 in Sequin B and 42 of 66 in the pooled comparison.

**Figure S4.**
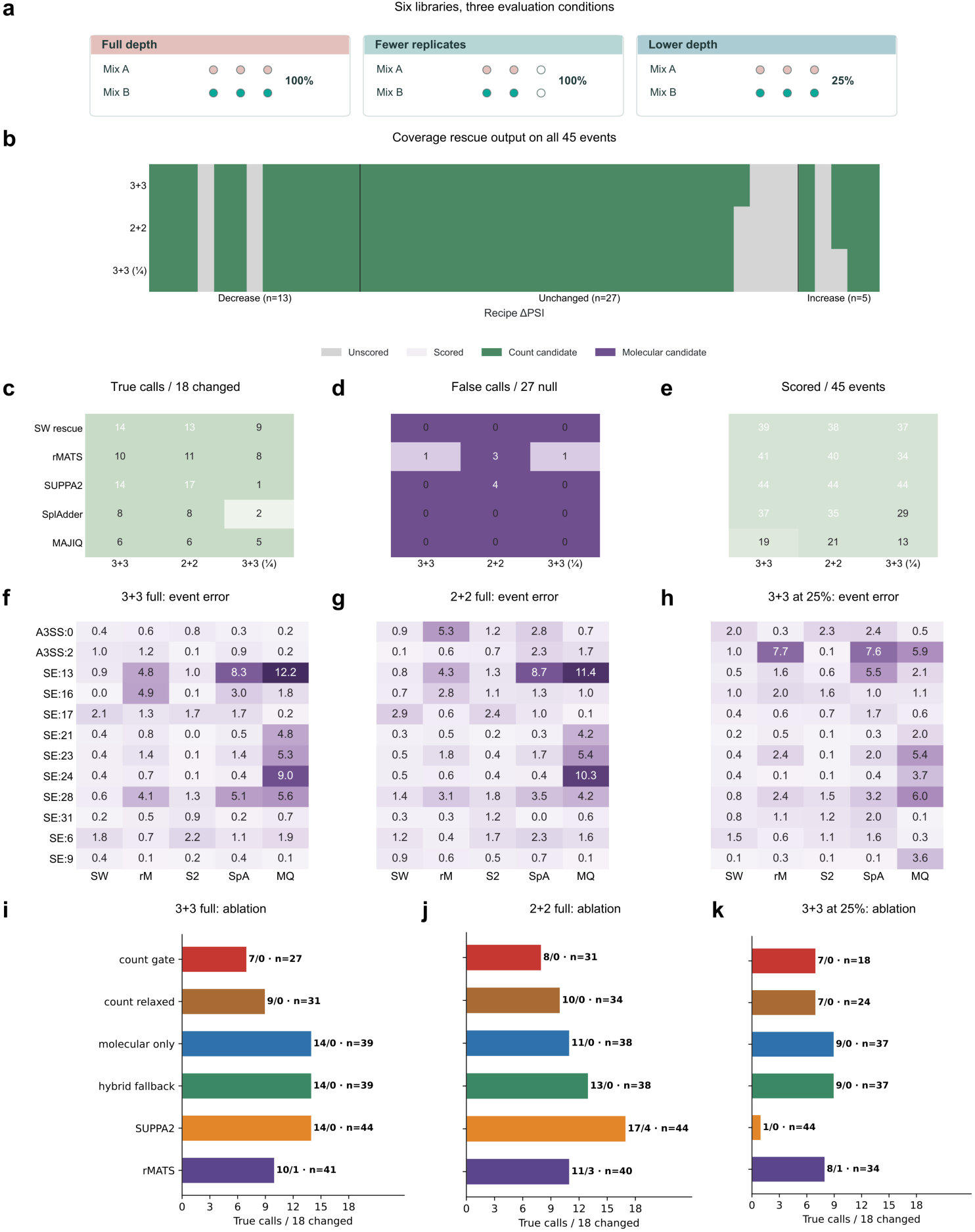
Event-level scores and differential splicing. **a**, Three sampling conditions constructed from the same six Sequin libraries. b, SpliceWeave coverage-rescue status across all 45 catalogue events, ordered by signed recipe ΔPSI. c–e, True calls, false calls and scoring coverage for five tools. Unscored events remain in the eligible catalogue. f–h, Absolute molecular ΔPSI error (pp) for all 12 events with estimates from every tool in every condition. i–k, Differential-splicing ablations for the three sampling conditions. SW, SpliceWeave. rM, rMATS. S2, SUPPA2. SpA, SplAdder. MQ, MAJIQ. SpliceWeave molecular rescue scores rank candidates and do not constitute calibrated significance tests.

**Figure S5.**
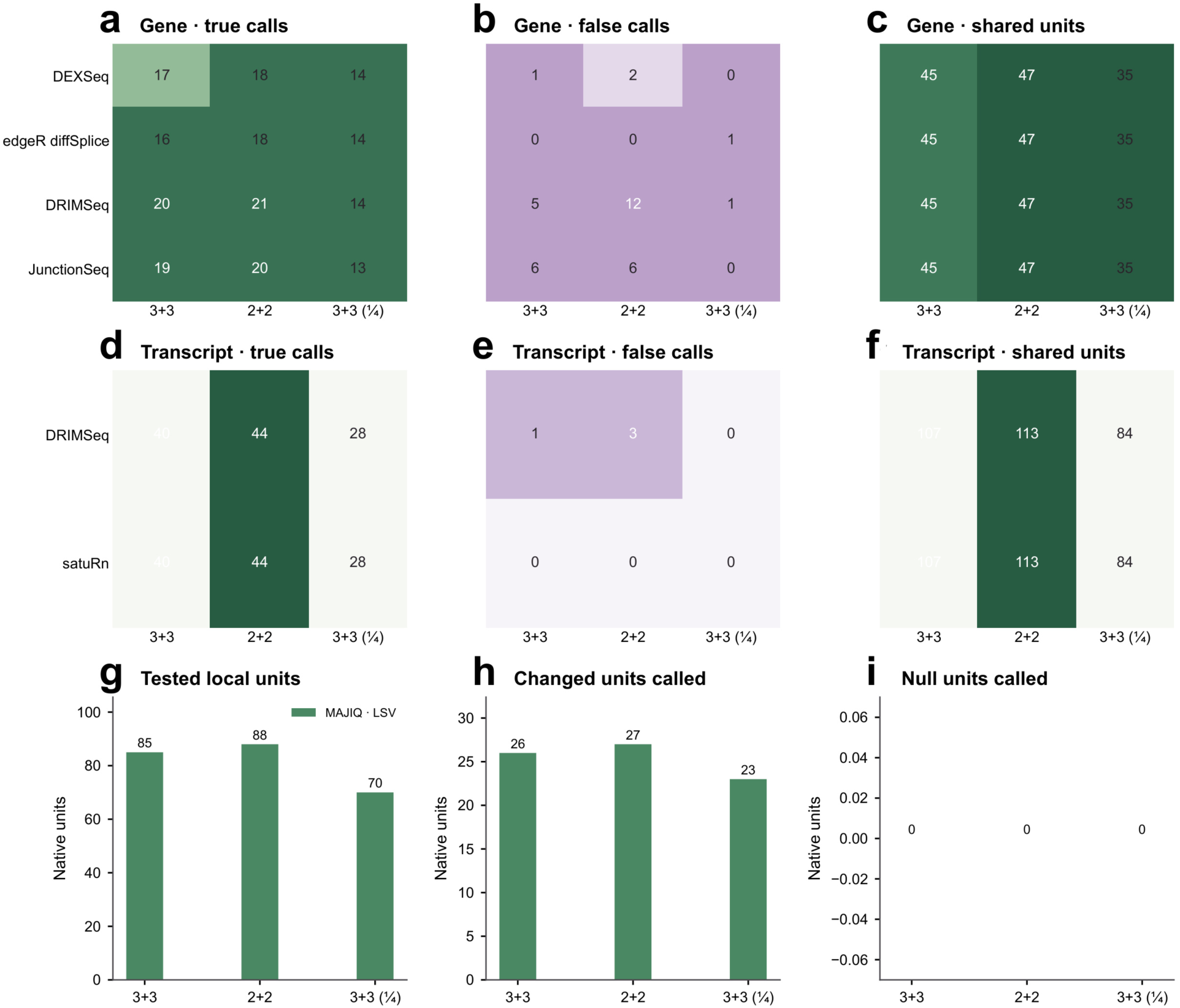
Gene, transcript and local splicing tests. **a–c**, True calls, false calls and shared testable genes for four gene-level methods. d–f, Corresponding counts for transcripts shared by DRIMSeq and satuRn. g–i, Tested local splicing variations, changed variations called and null variations called by MAJIQ. Columns within each panel correspond to full-depth 3+3, full-depth 2+2 and quarter-depth 3+3 sampling.

**Figure S6.**
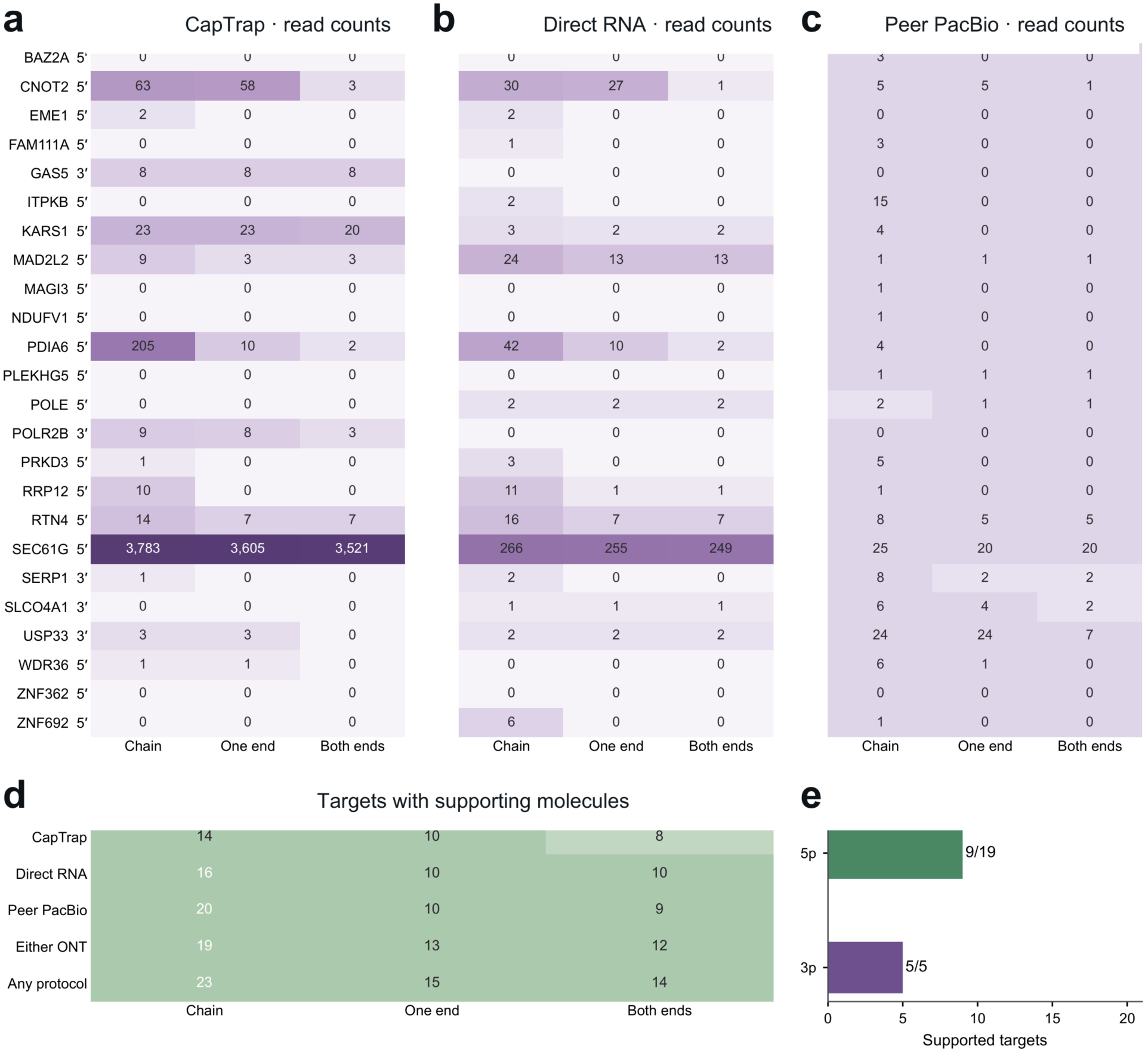
Public molecular support for 24 WTC11 targets. **a–c**, For 24 prespecified endogenous WTC11 targets, numbers of reads supporting the exact intron chain, that chain with the nominated end or that chain with both ends on the same molecule in CapTrap, direct RNA and peer PacBio libraries. End matching uses ±20 nt. Each row is a nominated WTC11 record and its target side. Printed values are counts and shading is logarithmic. d, Numbers of targets supported by individual protocols and their unions. Together, the additional ONT CapTrap and direct RNA libraries supported the exact intron chain for 19 of 24 targets. e, Both-end support after pooling evidence, split by nominated side. All 24 records were retained. These public observations reuse WTC11 material and do not constitute new targeted laboratory validation.

**Figure S7.**
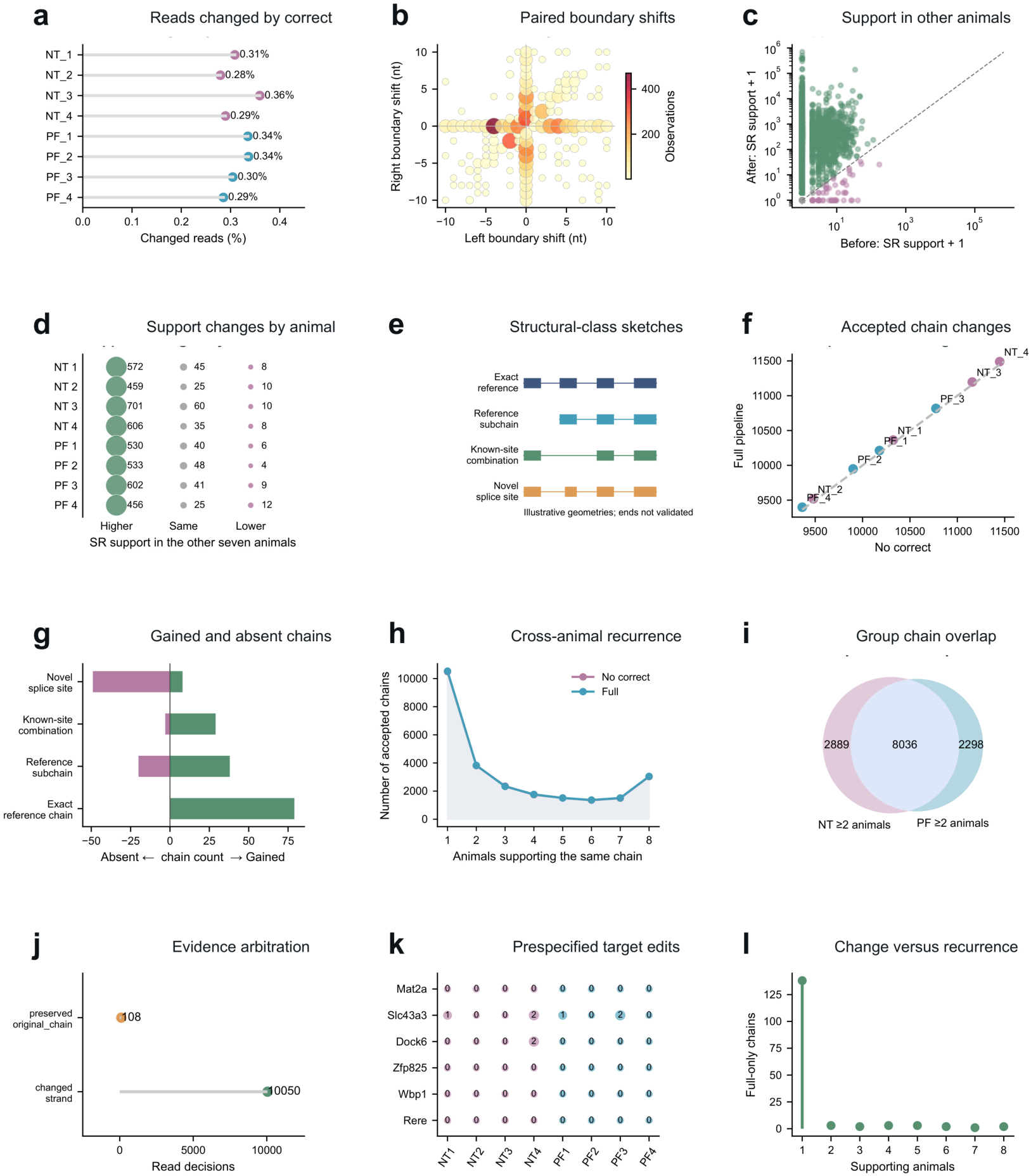
Junction correction and chain support across animals. **a,b**, Per-animal fractions of corrected reads and paired splice-boundary shifts. c,d, Short-read support in the other animals and per-animal changes in support. e, Illustrative structural classes. f,g, Accepted-chain counts and gains or losses by structural class. h,i, Cross-animal recurrence and overlap of chains detected in at least two animals per group. j,k, Evidence arbitration and edits at the six prespecified targets. l, Recurrence of chains unique to the full workflow. The correction arm used the SpliceAI veto for all eight animals.

**Figure S8.**
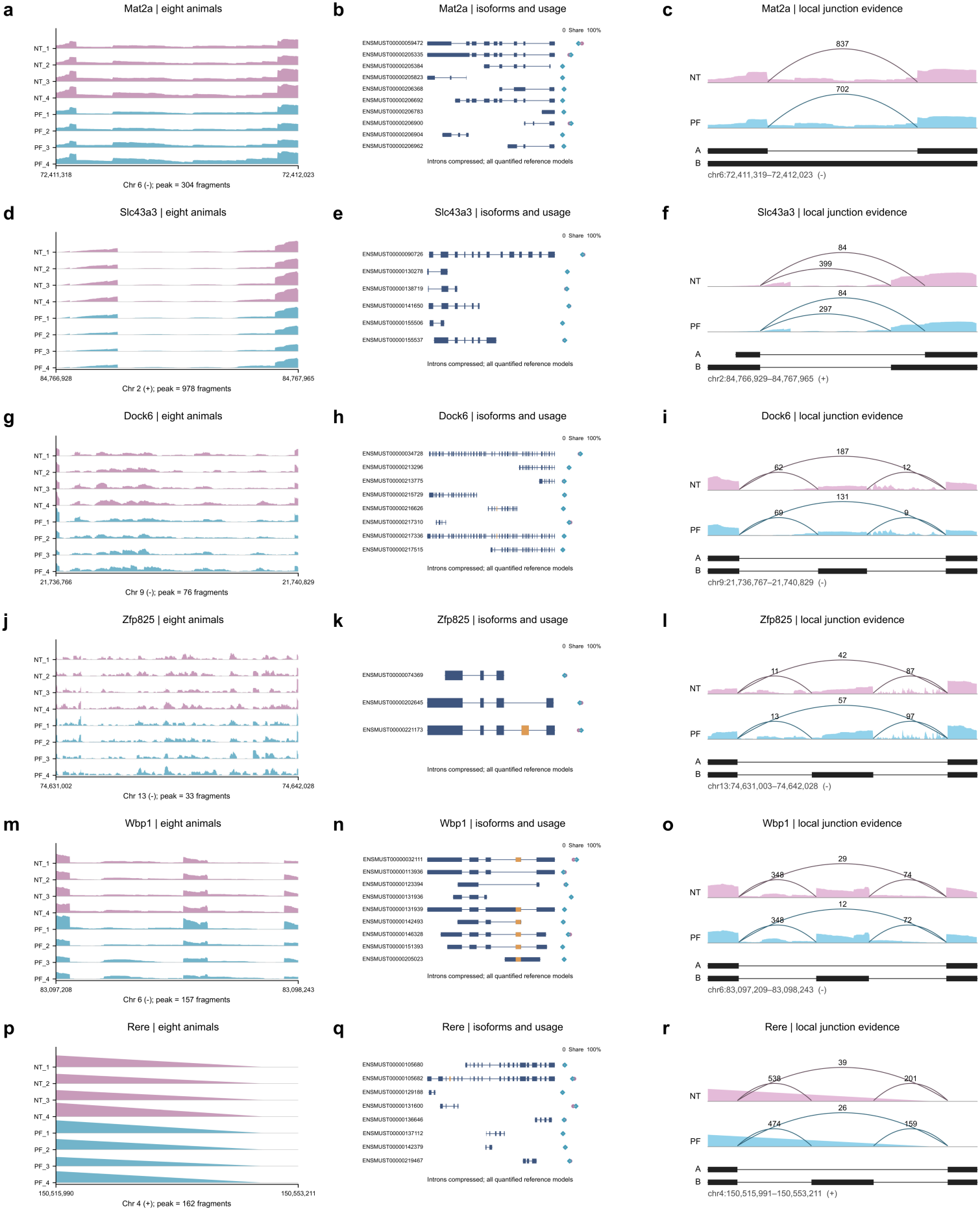
Locus-level evidence for six NT/PF targets. Per-animal read coverage, transcript structures and isoform usage, and local junction evidence, respectively, for Mat2a (a–c), Slc43a3 (d–f), Dock6 (g–i), Zfp825 (j–l), Wbp1 (m–o) and Rere (p–r).

**Figure S9.**
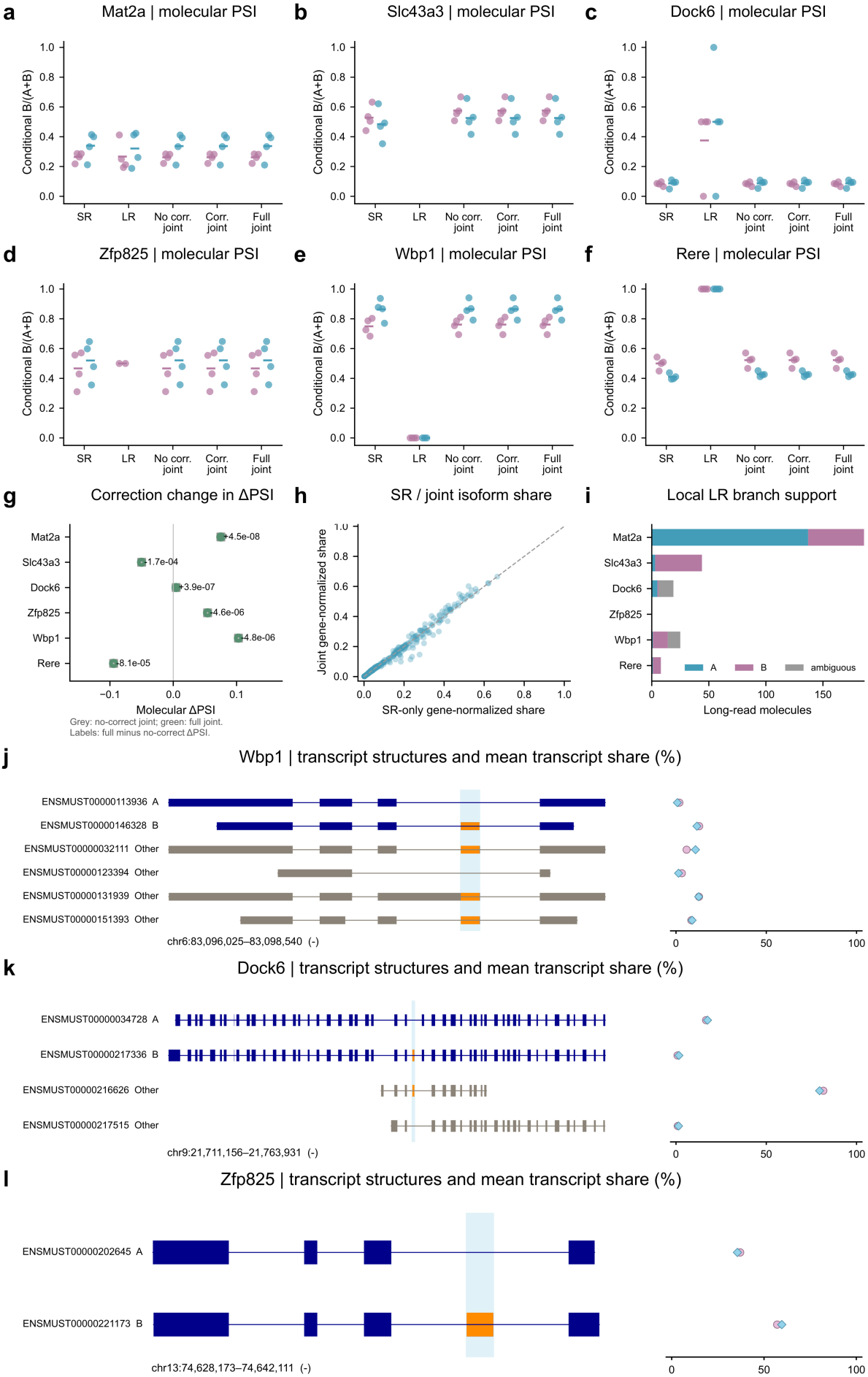
NT/PF molecular quantification and assay linkage. **a–f**, Per-animal conditional molecular B/(A+B) estimates for Mat2a (a), Slc43a3 (b), Dock6 (c), Zfp825 (d), Wbp1 (e) and Rere (f) across short-read, long-read and joint-quantification modes. g, Change in molecular ΔPSI after correction. h, Gene-normalized short-read and joint isoform shares. i, Long-read molecule support for each local branch. j–l, Transcript structures and mean transcript shares for Wbp1, Dock6 and Zfp825, respectively. In a–f, dots represent individual animals (four per group). Mauve and blue denote NT and PF, respectively.

**Figure S10.**
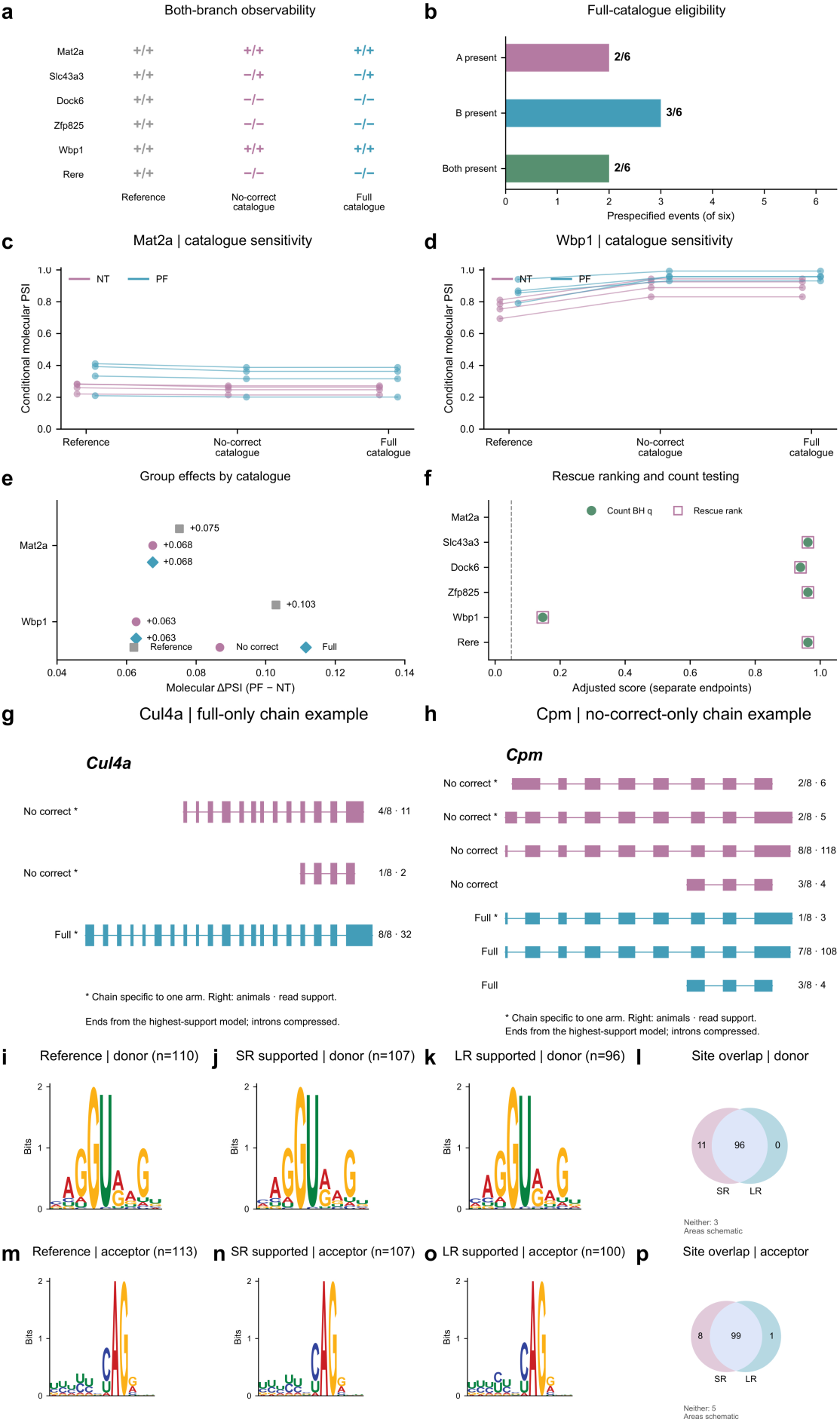
Catalogue observability and sensitivity analyses. **a**, Presence of the two event branches in the reference, no-correction and full catalogues. b, Numbers of prespecified events with branch A, branch B or both branches present in the full catalogue. c–e, Catalogue sensitivity for Mat2a and Wbp1 and estimated group effects by catalogue. f, Count-test adjusted values and exploratory rescue ranks. g,h, Example chains unique to the full workflow (Cul4a) or the no-correction analysis (Cpm). i–k, Donor sequence logos for reference sites, short-read-supported sites and long-read-supported sites, respectively. l, Overlap between short– and long-read-supported donor sites. m–p, The corresponding analyses for acceptor sites.

**Figure S11.**
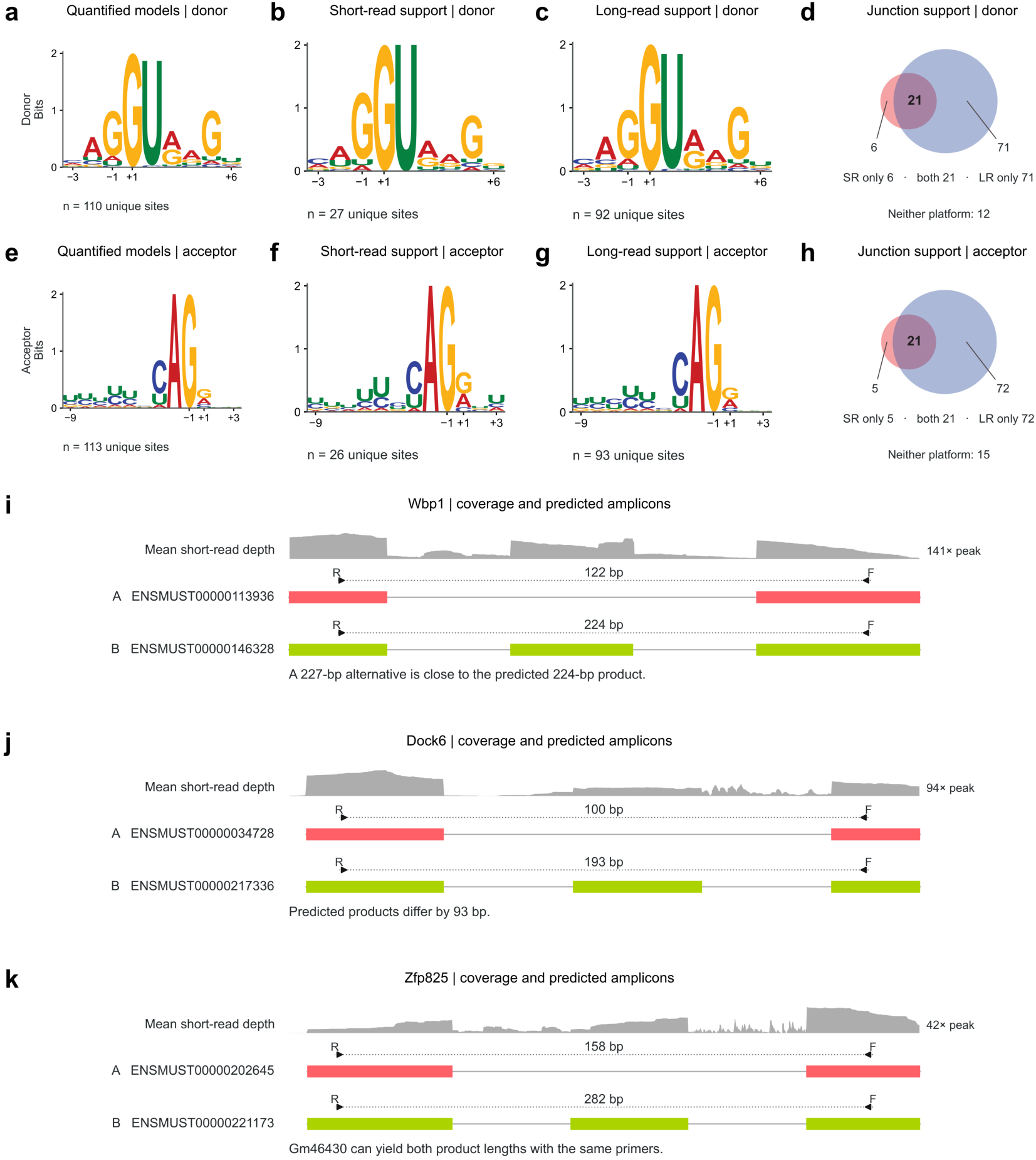
Splice-site context and predicted amplicons. **a–c**, Donor sequence logos at unique sites in quantified transcript models (a) and at sites with short-read (b) or long-read (c) junction support across the six NT/PF targets. d, Overlap of short– and long-read support at donor sites. e –h, Corresponding acceptor sequence logos (e–g) and support overlap (h). i–k, Mean short-read depth, transcript structures, primer positions (F, forward; R, reverse) and predicted amplicon lengths for Wbp1 (i, 122 and 224 bp), Dock6 (j, 100 and 193 bp) and Zfp825 (k, 158 and 282 bp). For Wbp1, a predicted 227-bp alternative is close in size to the 224-bp product. For Zfp825, the same primers can yield both product lengths from Gm46430.

**Figure S12.**
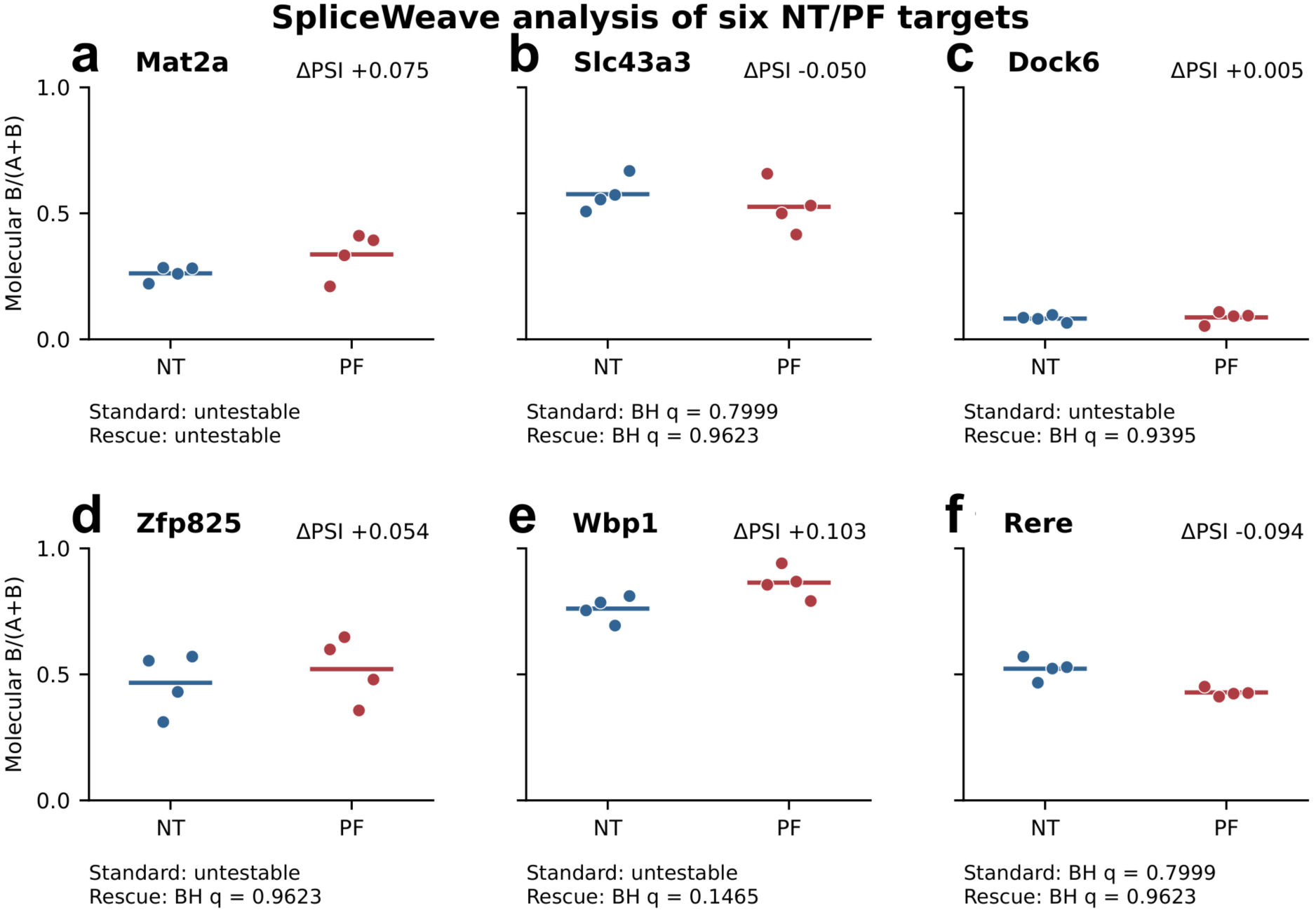
SpliceWeave analysis of six NT/PF targets. **a–f**, SpliceWeave analysis of six prespecified mouse-lung events. Dots represent four NT and four PF sequencing animals; horizontal lines show group means of conditional joint molecular B/(A+B). Each panel lists PF minus NT mean molecular fraction, standard count-test BH q and optional coverage-rescue count-test BH q. A missing q is labelled untestable; Mat2a lacks a full-intron short-read observation. The count-test q-values and molecular fractions have different estimands. The rescue score is exploratory. No event met BH q≤0.05.

## Supplementary table legends

**Table S1 | Junction-correction outcomes**

Correction outcomes by dataset and method, including initially incorrect and correct observations, restored or repaired observations, damaged observations, wrong-to-wrong changes and unreported outputs. Denominators are reported for each comparison. The workbook also includes the dataset sources, study and public-file registers, a molecular-origin inventory and the NT/PF study design. The Sequence veto sheet reports paired repairs and damage in the source-labelled mouse and external mouse chr9 simulations.

**Table S2 | Complete intron-chain reconstruction**

Per-input and cohort-level precision, recall and F1 for complete intron chains, with truth and prediction counts. Companion sheets report paired additions and losses, bootstrap intervals and source-gene attribution. The sequence_only label denotes an assembly control, distinct from the upstream splice-site correction veto.

**Table S3 | Differential-splicing event results**

Event-level results for the 45-event catalogue and the matched 12-event set, including tested and untested events, calls, molecular ΔPSI estimates and absolute-error summaries. Molecular estimates and count-based significance tests are distinct quantities.

**Table S4 | Differential-splicing ablation results**

Summary and event-level results for the tested count-gate and rescue configurations. The workbook reports tested, changed and unchanged events, true and false calls, estimates and adjusted significance values where available.

**Table S5 | Complementary native-unit splicing tests**

Results for complementary gene-, transcript– and local-event analyses in each method’s native unit. Native adjusted P values or q values and tested-unit denominators are retained; results across different units are not pooled.

**Table S6 | NT/PF samples and assembled chains**

Per-animal sequencing input, eligibility, junction-correction outcomes and assembly-locus counts, together with chain counts by analysis mode. The Sequence veto sheet gives paired per-animal correction counts with and without the veto. Distinct original boundaries are counted within each animal.

**Table S7 | NT/PF isoform abundance and event usage**

Transcript abundance estimates and per-animal branch-use estimates under the listed analysis modes, including fixed-catalogue and end-to-end event usage. The molecular B fraction is calculated from reported branch abundances; missing estimates remain distinct from zero.

**Table S8 | Six prespecified NT/PF events and count tests**

Event definitions and branch structures, standard, relaxed and coverage-rescue count-test results, per-animal long-read branch counts and splice-site evidence. Testability and BH-adjusted q values are reported for each event and setting.

**Table S9 | Primers and expected products for semi-quantitative RT–PCR of the six prespecified alternative-splicing events**.

Product sizes refer to the predicted amplicons.

## Abbreviations

BAM: binary alignment/map
BED: browser extensible data
BH: Benjamini–Hochberg
GTF: Gene Transfer Format
IR: intron retention
LRGASP: Long-read RNA-Seq Genome Annotation Assessment Project
MAP: maximum a posteriori
NCBI: National Center for Biotechnology Information
NT: non-treated control
ONT: Oxford Nanopore Technologies
PF: pulmonary fibrosis
PSI: percent spliced in
ΔPSI: change in percent spliced in
RIN: RNA integrity number
RNA-seq: RNA sequencing
RT–PCR: reverse transcription PCR
SIRV: spike-in RNA variant
SRA: Sequence Read Archive
TPM: transcripts per million
TV: total variation

